# Uncovering neuronal diversity and the neurogenic potential of glial cells of the adult zebrafish enteric nervous system

**DOI:** 10.64898/2026.12.14.770181

**Authors:** Tiffany A Heanue, Elina Fourli, Michael Shapiro, Anna Laddach, Sarah McCallum, Stefan Boeing, Yuuki Obata, Vassilis Pachnis

## Abstract

**Background & Aims:** Enteric nervous system (ENS) cell populations participating in constitutive adult neurogenesis from zebrafish ENS glia (EGCs) are incompletely defined. Characterising adult zebrafish ENS neurons and EGCs and comparing with larval zebrafish and adult mammalian ENS cells aims to bridge model system and human studies.

**Methods:** Single-nuclei RNA-sequencing (snRNA-seq) of adult zebrafish ENS cells from *Tg(−4725sox10:Cre;βactin-LoxP-STOP-LoxP-hmgb1-mCherry)* animals was performed. RNA *in situ* hybridization validated cell population markers, including in *Gt*(*foxd3-mcherry*)*^ct110aR^* transgene-expressing EGCs. EdU-labelling identified newborn neurons. snRNA-seq data was combined/integrated with published single-cell RNA-seq (scRNA-seq) data from larval zebrafish and adult mouse/human ENS cells for age/species comparisons.

**Results:** Adult ENS snRNA-seq identified distinct neuronal populations (cholinergic, nitrergic, serotonergic, neurotensinergic) with a defining transcription factor expression code (*gata3*, *ebf1a*, *bnc2*, *id2b*, respectively). Also identified were *sox10*^+^, *Gt*(*foxd3-mcherry*)*^ct110aR^*-expressing EGCs co-expressing novel markers *scn4ab* and *itgb4*, with subsets displaying profiles of proliferation (*pcna/mcm5* expression) or neurogenesis (*ascl1a*/*her4* expression). EdU-labelling shows major neuronal subtype generation during adulthood. Analysis of combined larval, juvenile and adult sn/scRNA-seq datasets revealed a neurogenic cell trajectory from ENS progenitors/EGCs (*sox10*/*scn4ab* expressing) to distinct neuronal subpopulations. Integration of adult zebrafish, mouse and human ENS sn/scRNA-seq datasets revealed highly similar nitrergic neurons, with other populations showing divergent neurochemical/transcription factor profiles, while EGCs share expression of *SOX10*, *NOTCH1/2* and *ITGB4* (not *GFAP*/*S100B*).

**Conclusions:** Our study identified molecularly defined steps in the progression of zebrafish EGCs towards differentiation of the four major neuronal populations present in the adult ENS, reflecting a mechanistic continuum from larval neurogenesis. Our cross-species ENS comparative analysis highlighted similarities and differences, a step towards understanding differing neurogenic potentials of adult EGCs in zebrafish and mouse and uncovering the core logic of ENS circuitry.

## Introduction

The enteric nervous system (ENS) of vertebrates encompasses all gut-intrinsic neuroglial networks that regulate key aspects of gastrointestinal physiology and host defence (Rao and Gershon 2018; Schneider, Wright, and Heuckeroth 2019; Sharkey and Mawe 2023). In mammals, all ENS neurons, along with glial cells, are organised in two concentric rings of interconnected ganglia, the outer myenteric and inner submucosal plexus (Sharkey and Mawe 2023). Traditionally, ENS neurons have been subdivided on the basis of morphological, neurochemical, neurite projection and electrophysiological criteria (Furness 2012; Sang and Young 1996; Costa and Brookes 2008), but recent transcriptomic studies have extend our understanding of molecular diversity in the mammalian ENS (Drokhlyansky et al. 2020; Guyer et al. 2023; May-Zhang et al. 2021; Morarach et al. 2021; Wright et al. 2021; Zeisel et al. 2018). These studies promise to uncover the rules of organization and connectivity of ENS neurons and help us understand the mechanisms underpinning the stereotypic activity and reflex responses of intestinal neural circuits. ENS glial cells (EGCs) are a unique population of peripheral glia, which in addition to being present in the ganglionic niche in tunica muscularis and the submucosa, are dispersed in all layers of the gut wall, from the serosa to the lamina propria, and have the potential to establish functional interactions with virtually all intestinal cell types (Sharkey and Mawe 2023). Indeed, recent studies have demonstrated that, beyond their canonical neuroprotective and neuroregulatory roles (Seguella and Gulbransen 2021; Boesmans et al. 2021), mammalian EGCs play key roles in the maintenance of the epithelial barrier, immune homeostasis and tissue repair in the gut (Progatzky and Pachnis 2022). Furthermore, mammalian ENS glial cells preserve the neurogenic potential of ENS progenitors, which can be unleashed under certain experimental conditions, including cell culture plating. This results in the rapid downregulation of mature homeostatic markers and the concomitant activation of neurogenic programs that lead to the generation of multiple subtypes of ENS neurons (Laddach et al. 2023). We have provided evidence that the character of mature EGCs is dictated by their developmental past/developmental trajectory and encoded by a transcriptomic and chromatin accessibility profile that allows the cells to retain the neurogenic potential, while acquiring canonical glial functions and tissue regulatory roles (Laddach et al. 2023).

Although historically ENS research has focused on mammalian species, both avian and teleost model organisms have been used, mainly in developmental studies (Heanue, Shepherd, and Burns 2016). In particular, the powerful genetics, accessibility for live imaging and *in vivo*, spatiotemporal mapping of gut peristalsis highlight zebrafish as a valuable model for dissecting the developmental mechanisms underpinning the assembly of functional intestinal neural circuits (Ganz 2018; Kuil et al. 2020; Uribe 2024). However, much of this work has focused on embryonic and larval stages, with relatively few studies addressing the diversity and properties of ENS neurons and glial cells in adult zebrafish. Thus, by investigating the expression of a set of neurochemical markers in the adult zebrafish ENS, Uyttebroek and colleagues identified several neuronal subclasses and suggested that the diversity of ENS neurons is comparable to the mammalian ENS (Uyttebroek et al. 2010; Uyttebroek et al. 2013). Furthermore, we characterized recently the morphological features and molecular profile of adult zebrafish EGCs and demonstrated that they can be identified by markers of neural crest stem cells and brain radial glial cells and undergo neuronal differentiation at a steady state throughout life (McCallum et al. 2020). Nevertheless, a detailed characterization of zebrafish ENS neurons, the relationship of ENS neuron subtypes to those in mammals and the basis of the proliferative and neurogenic properties of zebrafish EGCs remain unknown.

Here, we use single cell transcriptomics to investigate the molecular profile of adult zebrafish ENS neurons and glial cells. Our analysis extends previous immunohistochemical studies and provides a range of new molecular markers, including a set of transcription factors, that delineate discrete neuronal cell populations in the gut. In addition, our analysis extends our understanding of EGCs and identifies molecular steps that characterise their transition from quiescent to proliferative and neurogenic states. By combining our datasets from mature zebrafish ENS with published data from developmental stages, we identify conserved features suggesting that neurogenesis from adult glia is mechanistically similar to neurogenesis from larval ENS progenitors. Lastly, comparing equivalent data in zebrafish, mouse and human provides insights into differing neurogenic potentials of glia and into the mechanisms of establishing ENS neuron diversity.

## Results

### Transcriptional characterisation of the zebrafish ENS

To characterise the transcriptome of the adult zebrafish ENS at single cell resolution, we modified the strategy we employed previously for bulk nuclei RNA-seq of the ENS (McCallum et al. 2020; Obata et al. 2022). We sort-purified Cherry^+^ nuclei from myenteric gut preparations from *Tg(−4725sox10:Cre;βactin-LoxP-STOP-LoxP-hmgb1-mCherry)* transgenic fish (referred to hereafter as *Tg(sox10:Cre;Cherry*) (Rodrigues et al. 2012; Wang et al. 2011) and performed snRNA-seq. The resulting dataset consisted of 1995 high-quality nuclei. (Suppl. Fig. 1A-B, see Methods for details). Louvain clustering and gene marker analysis identified 9 neuronal clusters (1-9) and 1 glia cluster (0), while three smaller clusters (10-12) expressed low levels of pan-neuronal or glial markers (McCallum et al. 2020) and remain unclassified (Fig. 1A and Suppl. Fig. 1C-E).

**Fig. 1.**
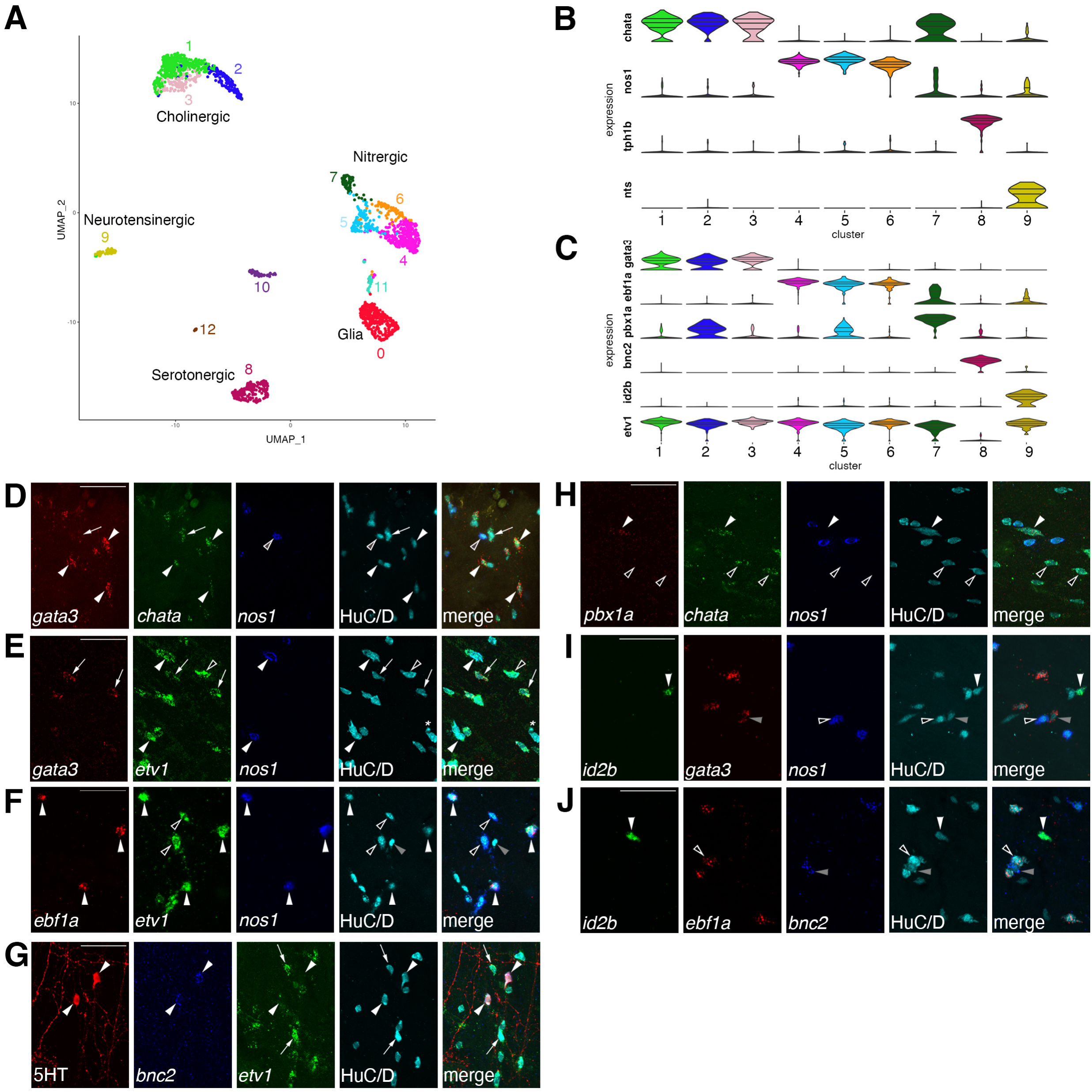
snRNA-seq identifies neuronal subpopulations of the adult zebrafish ENS with characteristic gene expression profiles, including distinct transcription factor expression. **(A)** Uniform manifold approximation and projection (UMAP) representation of sequenced nuclei from the adult ENS coloured by cluster. **(B-C)** Violin plots representing the log normalised gene expression of genes characteristic of ENS neuron subpopulations in each of the 12 adult ENS clusters. (**B**) Expression of *chata* defining cholinergic neurons, *nos1* defining nitrergic neurons, *tph1b* defining serotonergic neurons, and *nts* defining neurotensinergic neurons. (**C**) Expression of select transcription factors showing associations with particular neuronal clusters: *gata3* (1-3), *ebf1a* (4-6), *pbx1a* (7), *bnc2* (8), *id2b* (9) and *etv1* (1-7, 9). **(D)** Neurons expressing the cholinergic marker *chata* (green) also express *gata3* (red, solid arrowheads) and do not express *nos1* (*nos1^+^* neuron indicated with outline arrowhead). Note also the presence of *chata*^+^*gata3*^-^ cells (arrow). **(E)** Neurons expressing *gata3* (red, arrows) form part of the *etv1*-expressing population (green), but do not express *nos1* (blue, solid arrowheads). Note *etv1* is also expressed in *gata3^-^nos1^-^* neurons (outline arrowhead). **(F)** Neurons expressing the nitrergic marker *nos1* (blue) also express *ebf1a* (red, solid arrowheads) and these neurons form part of the *etv1* expressing population (green) (solid arrowheads, outline arrowheads). Note *etv1* is not expressed in all neurons (grey arrowhead). **(G)** Neurons immunoreactive for 5-HT (red, arrowheads) express *bnc2* (blue) and do not express *etv1* (green, arrows). **(H)** *pbx1a* is expressed in a subset of neurons (red, solid arrowhead) that express *chata* (green) and do not express *nos1* (blue). *pbx1a* is not expressed in all *chata*^+^ neurons (outline arrowheads). **(I-J)** *id2b* is expressed in neurons that are not cholinergic, nitrergic or serotonergic: **(I)** Neurons expressing *id2b* (green, white arrowhead) do not express the cholinergic marker *gata3* (red, grey arrowhead) or the nitrergic marker *nos1* (blue, outline arrowhead) **(J)** and similarly neurons expressing *id2b* (green, white arrowhead) do not express the nitrergic marker *ebf1a* (red, outline arrowhead) or the serotonergic marker *bnc2* (blue, grey arrowhead). Images in D-J are max projections of short confocal stacks, with 50µm scale bars shown in the first panels.

Neuronal clusters 1-3 expressed *chata* and clusters 4-6 expressed *nos1* and corresponded to cholinergic and nitrergic ENS neurons, respectively. Cluster 7, defined by the expression of the receptor tyrosine kinase *alk*, was associated with the group of nitrergic neurons in UMAP space, but expressed *chata*, suggesting that it possessed a somewhat mixed expression profile. Cluster 8 expressed genes related to serotonin biosynthesis and re-uptake (*tph1b*, *ddc*, *slc6a4a*/*b*) and represents serotonergic neurons (Fig. 1A, B, Suppl. Fig. 1F-H, Suppl. Fig. 2A, Suppl. Table 1). The proportion of cholinergic (48%), nitrergic (35%) and serotonergic (13%) neurons in our dataset (Suppl. Fig. 1J) is in broad agreement with previous immunohistochemical studies of adult zebrafish ENS (39% ChAT^+^, 23% nNOS^+^, 18% 5HT^+^) (Uyttebroek et al. 2010; Uyttebroek et al. 2013). Therefore, our transcriptomic data confirms the relatively high percentage of serotonergic neurons in the zebrafish ENS relative to mammals, in which they represent <1% of ENS neurons (May-Zhang et al. 2021). Finally, neurons in cluster 9 (4%) expressed *nts* (encoding the neuropeptides Neurotensin and Neuromedin N) and *cart2* and are referred to as neurotensinergic neurons (Fig. 1A, B; Suppl. Fig. 1I, Suppl. Fig. 2A).

In addition to genes of the main neurotransmitter biosynthesis pathways, several orthologs of genes marking mammalian ENS neuron subpopulations (Furness 2000; Qu et al. 2008) were expressed in equivalent neuronal subtypes of the zebrafish ENS. For example, *calb2a* and *vipb* were expressed by cholinergic and nitrergic neurons, respectively (Suppl. Fig. 2A, C, F). However, we also observed divergent expression of commonly used markers of ENS subpopulations. For example, *adcyap1b* and *tac1* (encoding PACAP and Substance P, respectively) marked zebrafish nitrergic neurons (Suppl. Fig. 2A, E, H), while the orthologous mammalian genes *Adcyap1* and *Tac1* were expressed predominantly by cholinergic neurons (Drokhlyansky et al. 2020; Morarach et al. 2021; Wright et al. 2021). Also, *nmu* (encoding Neuromedin U) was widely expressed in zebrafish cholinergic clusters 1-3 (Suppl. Fig. 2A, D), but in the mouse and human ENS, *Nmu* defines a distinct cluster of Chat^+^ intrinsic primary afferent neurons (IPANs) (Morarach et al. 2021; May-Zhang et al. 2021). These divergent features of neuronal ‘coding’ (see also divergent expression of transcription factors, below) prevent a straightforward correlation of the functional role of ENS neuron subpopulations between teleosts and mammals based on individual molecular markers.

Our computational analysis also identified transcriptional regulators expressed by zebrafish ENS neuron subpopulations. Cholinergic neurons (*chata*^+^), nitrergic neurons (*nos1*^+^), cluster 7 neurons (*chata*^+^*alk*^+^), serotonergic neurons (*tph1b*^+^) and neurotensinergic neurons (*nts*^+^) were uniquely identified by *gata3*, *ebf1a*, *pbx1a*, *bnc2* and *id2b*, respectively. (Fig. 1C, Suppl. Fig. 2I, Suppl. Table 2). Interestingly, with the exception of *bnc2*^+^ serotonergic neurons, all zebrafish ENS neurons express the transcription factor *etv1* (Fig. 1C, Suppl. Fig. 2I). This feature reproduces the mutually exclusive expression of *Etv1* and *Bnc2* in the mammalian ENS, although in the latter these factors mark nitrergic and cholinergic neurons respectively (Morarach et al. 2021). *In situ* gene expression analysis on myenteric preparations from adult zebrafish gut validated the co-expression of *gata3* with *chata* and *etv1* in ENS neurons of wild type animals (Fig. 1D, E) and with the fluorescent reporter Dendra, which marks cholinergic ENS neurons in *TgBAC(chata:GAL40VP16^mpn20^; UAS:Dendra-kras)* transgenic zebrafish (Suppl. Fig. 3A) (Forster et al. 2017). We also confirmed co-expression of *ebf1a* and *etv1* in nitrergic neurons (Fig. 1F). As predicted, *bnc2* was expressed by 5-HT^+^ serotonergic neurons (Fig. 1G) but was excluded from ENS neurons expressing *etv1* or *gata3* in wild type and *Tg(SAGFF217B;UAS:mmCherry)* transgenics (McCallum et al. 2020) (Fig. 1G, Suppl. Fig. 3B). *pbx1a* labelled a subset of *chata*^+^*nos1*^-^ ENS neurons (Fig. 1H), further suggesting that it is a marker of cluster 7 ENS neurons. Finally, as predicted from our computational analysis, *id2b*-expressing ENS neurons (neurotensinergic) were negative for *gata3*, *nos1*, *ebf1a* and *bnc2* (Fig. 1I, J). Taken together, our experiments demonstrate broad similarities in the molecular profile of teleost and mammalian ENS neurons, but they also highlight interesting differences, including the divergent percentage of specific neuronal populations (such as the serotonergic neurons) and the context-dependent deployment of neuroactive molecules and transcription factors.

Consistent with our previous observations (McCallum et al. 2020), the ENS glial cell (EGC) cluster (cluster 0) was negative for *gfap* and *s100b*, but expressed *sox10* and *foxd3* (Fig. 2A, Suppl. Table 1). Surprisingly, despite the marking of EGCs by the transgenic reporter *Tg(her4.3:EGFP)* (McCallum et al. 2020), *her4* transcription factor paralogues (*her4.1*, *her4.2*, *her4.3*, *her4.4* and *her4.2.1*) were detected in only a small number of glial cells (Fig. 2A). However, DGE analysis revealed that EGCs abundantly express two novel genes, *scn4ab* (a member of the family of voltage gated sodium channels) and *itgb4* (*integrin, subunit beta 4*) (Fig. 2A-C, Suppl. Fig. 2A, Suppl. Table 1). *In situ* hybridization validated expression of *scn4ab* by HuC/D^-^Cherry^+^ ENS cells in myenteric preparations of *Tg(sox10:Cre;Cherry)* transgenics (Fig. 2D). In *Tg(her4.3:EGFP)* transgenics, the population of ENS cells expressing *scn4ab* included the Sox10^+^GFP^+^ cells, but also Sox10^+^GFP^low/-^ cells (Fig. 2E), indicating that this GFP reporter marks a subset of EGCs. We also demonstrated that the *Gt*(*foxd3-mcherry*)*^ct110aR^* fluorescent reporter gene trap line (referred to hereafter as *Gt(foxd3-mCherry*) (Hochgreb-Hagele and Bronner 2013) marked all *foxd3* expressing cells (Fig. 2F), thus largely reproducing the expression of the endogenous locus. However, a small number of Cherry^+^ cells in the gut of *Gt(foxd3-mCherry*) animals were negative for *foxd3* mRNA (Fig. 2F), suggesting that these cells are transitioning to a *foxd3* negative neuronal precursor state (McCallum et al. 2020), but remain positive for Cherry due to perdurance of the reporter. Consistent with this idea, we occasionally detected cells expressing low levels of *Gt(foxd3-mCherry*) and low levels of HuC/D (Suppl. Fig. 4A). As expected, in the gut of double *Gt(foxd3-mCherry*);*Tg(her4.3:EGFP)* transgenics, GFP marked only a subset of Cherry^+^ ENS cells, but Cherry^+^ cells co-expressed *scn4ab* (Fig. 2G). Finally, *itgb4* was expressed by HuC/D^-^Cherry^+^ ENS cells of *Gt(foxd3-mCherry*) transgenics (Fig. 2H), indicating that it is also an excellent EGC marker. Taken together, our expression analysis identified novel markers (*scn4ab* and *itgb4* genes) and transgenic reporters (the *Gt(foxd3-mCherry* transgenic) as new resources for the study of EGCs in zebrafish.

**Fig. 2.**
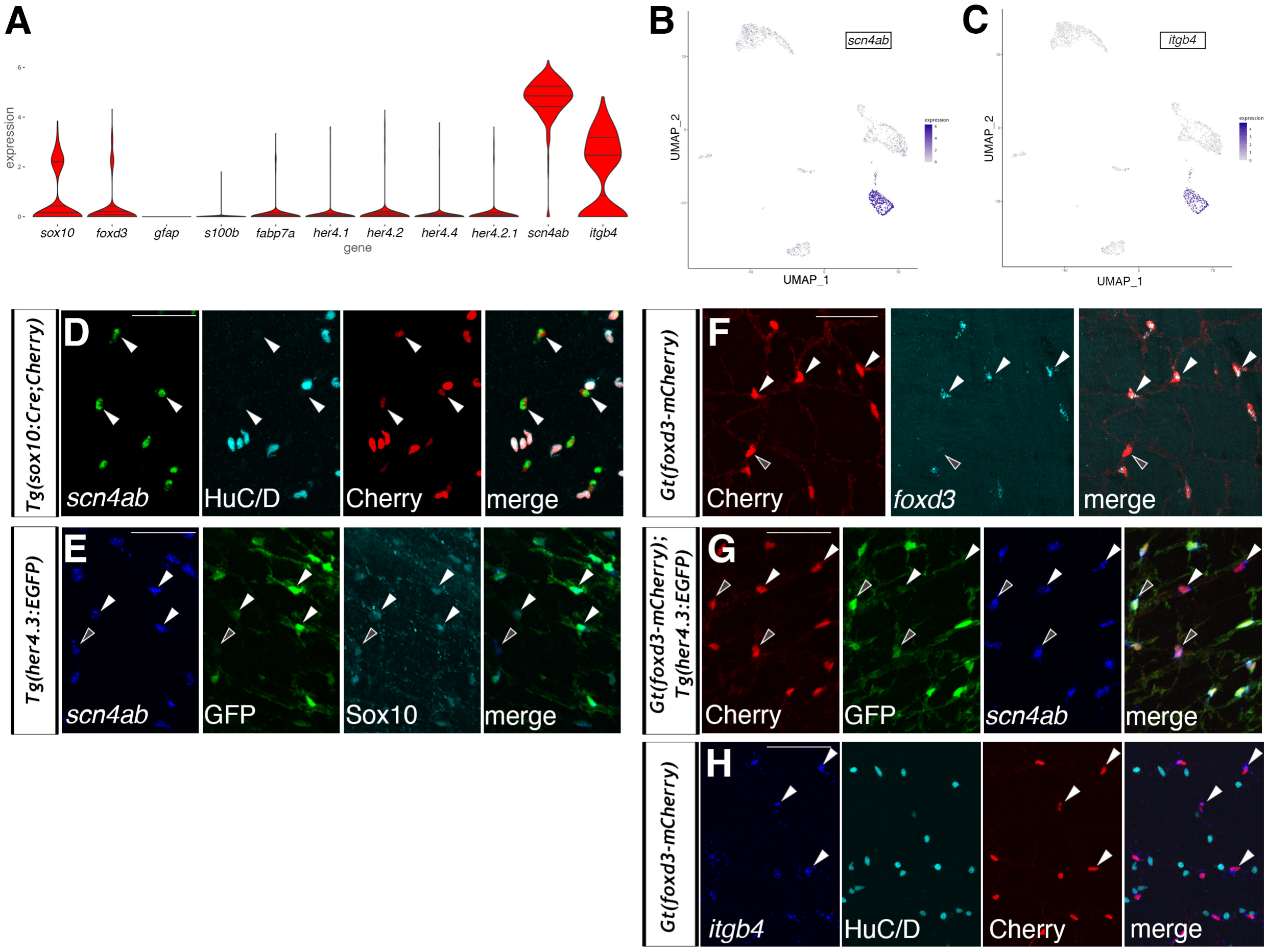
Characterisation of adult zebrafish ENS glia. **(A)** Violin plots representing the log normalised gene expression within glia cluster 0 of genes routinely used to characterise vertebrate glia (*gfap, s100b*, *fabp7*), implicated in previous studies of zebrafish ENS glia (*sox10*, *foxd3*, *her4.1, her4.2, her4.4, her4.2.1*) or arising as enriched markers in this study (*itgb4*, *scn4ab*). **(B-C)** Log normalised gene expression of *scn4ab* **(B)** or *itgb4* **(C)** in individual cells depicted on the adult snRNA-seq UMAP (Fig. 1A), showing broad expression of these marker genes in the glia cluster (cluster 0). **(D-H)** Adult gut myenteric preparations from select zebrafish transgenics (*Tg(sox10:Cre;Cherry)* (D), *Tg*(*her4.3:EGFP)* (E)), *Gt(foxd3-Cherry)* (F, H) or *Gt(foxd3-Cherry)*;*Tg(her4.3:EGFP)* (G)) analysed for RNA expression and immunohistochemistry. Representative cells indicated. **(D)** Cells expressing *scn4ab* (green, arrowheads) correspond to non-neuronal cells (HuC/D^-^, cyan) of the ENS lineage (*Tg(sox10:Cre;Cherry*)^+^ (Cherry^+^, red). **(E)** Expression of *scn4ab* (blue, arrowheads) overlaps with expression of *Tg(her4.3:EGFP)* (GFP^+^, green, solid arrowheads) and Sox10 immunoreactivity (cyan), though some *scn4ab*^+^Sox10^+^ cells do not express *Tg(her4.3:EGFP)* (outline arrowhead). **(F)** The *Gt(foxd3-Cherry)* transgenic expresses Cherry (Cherry^+^, red, arrowheads) in cells expressing *foxd3* RNA (cyan) (solid arrowheads). A subset of Cherry^+^ cells do not express *foxd3* (outline arrowhead). **(G)** The *Gt(foxd3-Cherry)* transgenic labels cells (Cherry^+^, red, arrowheads) that are *Tg(her4.3:EGFP)*^+^ (GFP^+^, green) and *scn4ab*^+^ (blue) (outline arrowhead), although some Cherry^+^ cells do not express GFP or express GFP at low levels (Cherry^+^GFP^low/-^*scn4ab*^+^) (solid arrowheads). **(H)** Expression of *itgb4* (blue) is expressed in Cherry^+^ (red) cells and absent from HuC/D^+^ (cyan) cells (arrowheads). Images in D-H are max projections of short confocal stacks, with 50µm scale bar shown in the first panels.

### EGCs as neuronal progenitors

Next, we investigated the glia to neuron differentiation in the zebrafish ENS (McCallum et al. 2020), we first subclustered the ENS glia from our snRNA-seq dataset. The original population of *scn4ab*^+^ EGC cells was further subdivided into 5 transcriptionally distinct clusters (Fig. 3A-C, Suppl. Table 3). Cluster 0 was enriched for transcripts encoding the AP1 transcriptional complex subunits FOS and JUN (including *fosl1a*, *fosb*, *fosab* and *jund*) and heat shock proteins (*hsp90aa1.2* and *hsp70.1* and *atf3*) (Fig. 3B, Suppl. Table 3), suggesting that cells in this cluster have activated stress responses, possibly as a consequence of tissue manipulation (Leven et al. 2023). Cluster1 was enriched in *nfatc2a*, *itih5* and *flncb* transcripts, while cluster 2-enriched transcripts included *nr1d2a*, *fkbp5* and *dedd1* (Fig. 3B, Suppl. Table 3). The expression of genes implicated in immunity (*nfatc2a*, *fkbp5*), metabolism (*nr1d2*) and maintenance of extracellular matrix (*itih5*), suggested that glial cells in these clusters have tissue regulatory and homeostatic functions. In contrast, cluster 3 was enriched for proliferation markers (*smc4*, *pola1*, *pcna* and *mcm5*) and exhibited elevated S phase and G2M phase cell cycle scores (Fig. 3B, Suppl. Fig. 5B-C, Suppl. Table 3). Finally, the small cluster 4 was enriched for the neural precursor and Notch target *her4* paralog genes (including *her4.1*, *her4.2*, *her4.2.1*) and other *Hes5* orthologs (*her15.1)* (Fig. 3B, Suppl. Fig. 5D-E), as well as the pro-neural transcription factor *ascl1a* (Popowycz et al. 2026) and the early neuronal marker gene *elavl4*, along with *enox1* and *neurl1aa*, genes associated with *ascl1a*-induced reprogramming of astrocytes to neurons (Rao et al. 2021) (Fig. 3B, Suppl. Fig. 5F, Suppl. Table 3). As shown by the heatmap in Fig. 3B, the expression of genes defining clusters 0-3 is heterogeneous, suggesting that the majority of glial cells in the adult zebrafish ENS transition between dynamic and interchangeable states. In contrast, the more uniform expression of neurogenic genes by cluster 4 suggests that this subset of glial cells is irreversibly committed to neuronal differentiation.

**Fig. 3.**
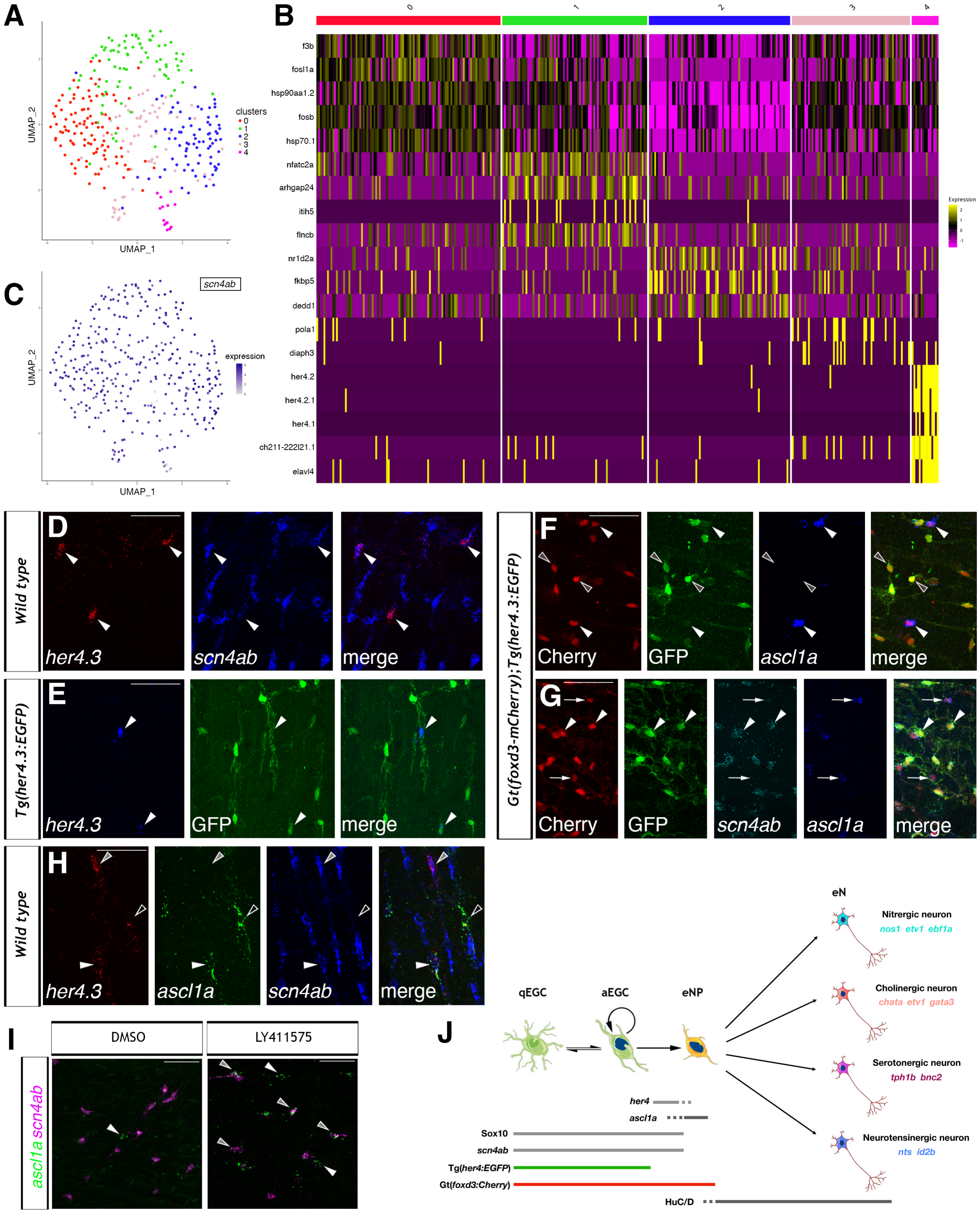
Analysis of ENS glia identifies new markers of ENS cell states during progression through neurogenesis. **(A)** UMAP of glial snRNA-seq data (adult glia cluster 0) coloured by glial subcluster. **(B)** Heat map depicting the scaled, log-normalised expression of the top 5 significant differentially expressed genes in each of the 5 glia subclusters (full list in Suppl. Table 3). **(C)** Log normalised gene expression of *scn4ab* in individual cells depicted on the adult glia subclustering UMAP (A). **(D-I)** Adult gut myenteric preparations of wild type or designated transgenic zebrafish lines analysed for RNA expression and immunohistochemistry. Representative cells indicated. **(D)** *her4.3* (red, arrowheads) is expressed in a small proportion of *scn4ab* expressing cells (blue). **(E)** Expression of *her4.3* (blue, arrowheads) is found in a non-overlapping pattern with *Tg(her4.3:EGFP)* (GFP^+^, green). **(F)** Expression of *her4.3* (red), *ascl1a* (green) and *scn4ab* (blue) show a combination of overlapping patterns, with *scn4ab*^+^*her4*^+^*ascl1a*^-^ cells (grey arrowhead), *scn4ab*^+^*her4*^+^*ascl1a*^+^ cells (solid arrowhead), and *scn4ab*^-^*her4*^+^*ascl1a*^+^ cells (outline arrowhead) observed. **(G)** *Gt(foxd3-Cherry);Tg(her4.3:EGFP)*-expressing cells (Cherry^+^GFP^+^, outline arrowheads) are interspersed with cells expressing *Gt(foxd3-Cherry)* but not *Tg(her4.3:EGFP)* (Cherry^+^GFP^-^, solid arrowheads). These Cherry^+^GFP^-^ cells express *ascl1a* (blue, solid arrowheads). **(H)** The *Gt(foxd3-Cherry)* transgenic labels some cells that are *ascl1a*^+^ (blue, arrows), but for which *scn4ab* expression is low or undetectable (cyan, arrows). Other Cherry^+^*scn4ab*^+^ cells are also observed (arrowheads). **(I)** Adult gut myenteric preparations from wild type zebrafish under control conditions (DMSO) or exposed to the gamma-secretase inhibitor LY411575 for 7 days (which induces ENS neurogenesis through Notch inhibition). A greater number of *ascl1a* expressing cells (green, arrowheads) are observed in LY411575 treated zebrafish relative in DMSO controls. In LY411575 treated zebrafish, expression of *ascl1a* (green) is variously observed in cells co-expressing *scn4ab* (magenta, grey arrowheads) and in cells in which *scn4ab* is low or absent (solid arrowhead). **(J)** Schematic depicting our expanded working model of adult zebrafish ENS neurogenesis adapted from McCallum et al., 2020, which includes means to identify glia cells, glia progressing through neurogenesis and maturation to distinct neuronal subtypes. We previously identified ENS glia (EGC) as a population labelled with GFP using the *Tg(her4:EGFP)* transgenic, and that EGCs are capable of proliferation (and taking up EdU, indicated with blue nuclei) and are presumed to transition between quiescent (qEGC) and activated forms (aEGC) (McCallum et al. 2020). We now identify *scn4ab* as a gene expressed in all glia, a population also immunoreactive for Sox10. Both of these markers are expressed in more cells than the original *Tg(her4:EGFP)* tool used to identify ENS glia, thus improving our ability to identify the non-neuronal component of the zebrafish ENS. We also show that glia undergoing neurogenesis (ENS neuronal progenitors, eNPs) can be identified by expression of *her4* transcripts and the proneural gene *ascl1a*, with dynamic expression of these two factors prior to differentiation into HuC/D^+^ ENS neurons. We further show that the *Gt(foxd3-mCherry*) gene trap transgenic is a tool to label all ENS glia, as well as glia undergoing neurogenesis. We additionally establish new markers of diverse ENS neuron (eN) subpopulations, including *nos1* for nitrergic neurons, *chata* for cholinergic neurons, *tph1b* for serotonergic neurons and *nts* for neurotensinergic neurons. Moreover, we identify transcription factors specific for each neuronal population, including *ebf1a*, *gata3*, *bnc2* and *id2b*, respectively. Modified from McCallum et al., 2020. Images in D-I are max projections of short confocal stacks, with 50µm scale bar shown in the first panels.

To further characterise the glia-to-neuron transition states, we compared the expression of glial and neurogenic markers on myenteric preparations from wild-type and transgenic reporter fish. Our previous demonstration that downregulation of the *Tg(her4.3:EGFP)* transgene is an early step in the differentiation of EGCs to neuronal cells (McCallum et al. 2020) suggested that the population of *scn4ab*^+^Cherry^+^GFP^low/-^ cells in the ENS of double *Gt(foxd3-mCherry*);*Tg(her4.3:EGFP)* transgenics (Fig. 2G) encompasses key transition steps in the glia to neuron trajectory. In support of this, we observed that the neuronal precursor gene *her4.3* was expressed in a small subset of *scn4ab*^+^ or *itgb4*^+^ glial cells in wild type animals and in GFP^low/-^ cells in *Tg(her4.3:EGFP)* transgenics (Fig. 3D-E, Suppl. Fig. 4B). We also showed that in the gut of *Gt(foxd3-mCherry*) transgenics or *Gt(foxd3-mCherry*);*Tg(her4.3:EGFP)* double transgenics, *ascl1a* is expressed in ENS cells with low expression of glia markers (Cherry^+/low^, Cherry^+/low^GFP^-/low^, *scn4ab*^-/low^ or *itgb4*^-/low^ cells (Fig. 3F, G, Suppl. Fig. 4C), consistent with the snRNA-seq data (Suppl. Fig. 5G). Also, triple *in situ* hybridization for *scn4ab*, *her4.3* and *ascl1a* in wild type gut tissue identified cells expressing different combinations of these genes (*scn4ab*^+^*her4.3*^+^*ascl1a*^-^, *scn4ab*^+^*her4.3*^+^*ascl1a*^+^ and *scn4ab*^-^*her4.3*^-^*ascl1a*^+^) (Fig. 3H). Together, these experiments indicate that *ascl1a* is upregulated in cells that have downregulated glial markers and progressed to more advanced stages of neurogenesis. However, enhanced neurogenesis induced by Notch inhibition (using the gamma-secretase inhibitor LY411575, (McCallum et al. 2020)) is associated with an increased number of *ascl1a*^+^*scn4ab*^+^ ENS glia (Fig. 3I). This observation, presumably reflecting the rapid transition of glial cells to a neurogenic state, further supports the idea that in the adult zebrafish gut, newborn ENS neurons are recruited from *scn4ab*^+^ resident glial cells. Taken together, our gene expression analysis has identified molecularly distinct stages in the progression of EGCs towards neuronal differentiation (Schematised in Fig. 3J).

We next asked whether adult zebrafish EGCs are capable of generating all major neuronal subtypes. To address this question, we exposed 3-month-old zebrafish to the nucleotide analogue EdU (5-ethynyl-2’-deoxyuridine) for 3 days to label proliferating glial cells (pulse) (McCallum et al. 2020) and characterized the subtype identity of newborn (EdU^+^) neurons 30 days later (chase) (Fig. 4A). We found that EdU^+^ neurons belonged to all major subtypes: cholinergic (19% ± 5.6 mean ± SD), nitrergic (43% ± 16) and serotonergic (7.3% ± 8.2) (Fig 4B-E). Furthermore, the proportion of EdU^+^ neurons in each of the three subtypes after 30 days of chase was 0.39% ± 0.36 for cholinergic, 0.38% ± 0.063 for nitrergic and 0.57% ± 0.62 for serotonergic (mean ± SD) (Fig. 4F). Interestingly, rare EdU^+^ cells at the end of the pulse period expressed the neuronal subpopulation-associated transcription factors *etv1* or *bnc2* and HuC/D (Fig. 4G, H), while in *Gt(foxd3-mCherry)* transgenics, a small number of Cherry^+^ cells were positive for *etv1* or *gata3* (Fig. 4I, J). Taken together, these experiments provide evidence that in adult zebrafish, ENS glia are capable of generating all major neuronal subtypes of the ENS and suggest that expression of subtype-specific transcription factors occurs at early stages of glia-to-neuron differentiation (Schematised in Fig. 3J).

**Fig. 4.**
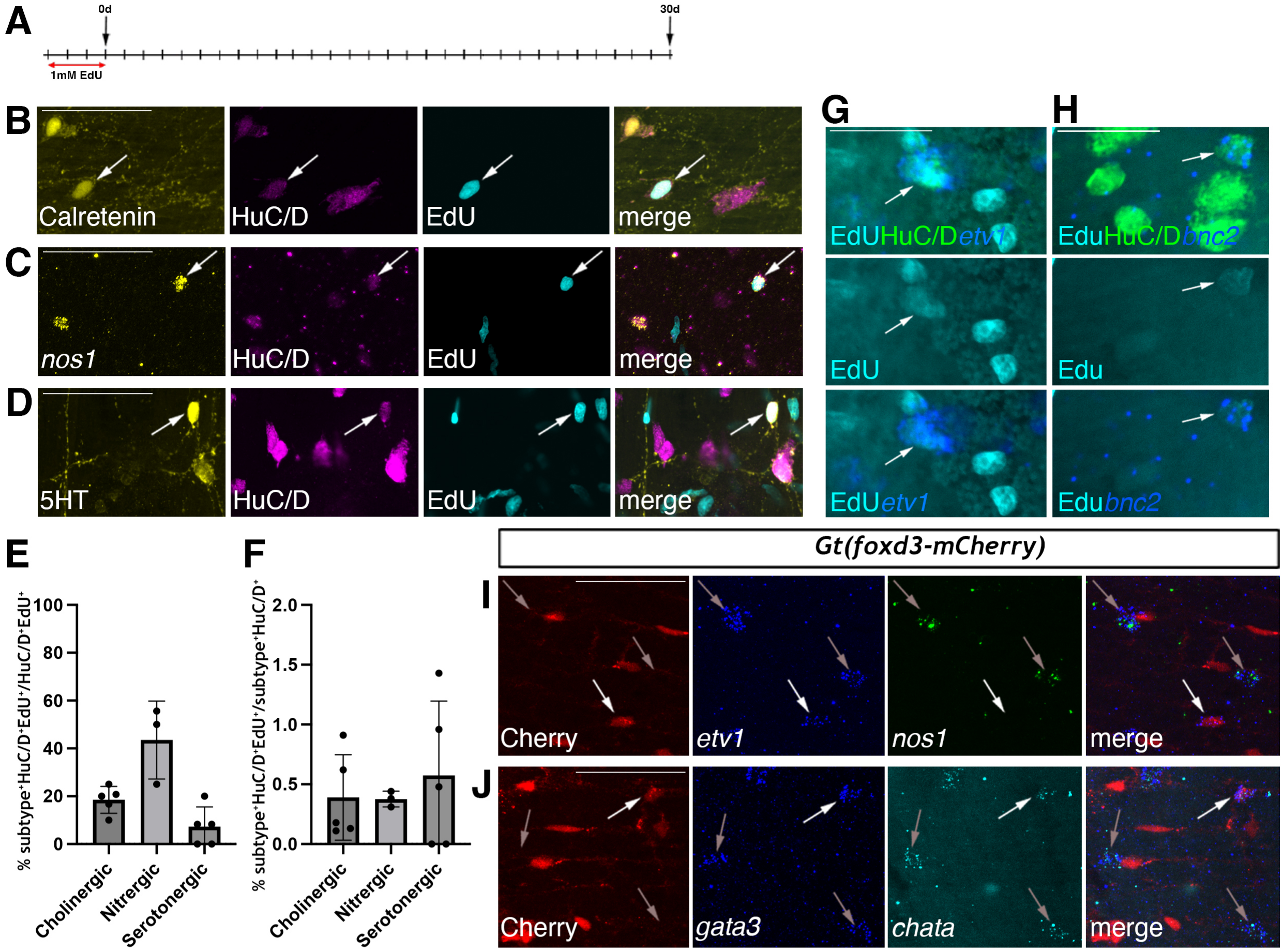
All major neuronal subpopulations are generated during adult homeostasis. **(A)** Schematic representation of the Edu proliferation assay in which adult (3-month-old) zebrafish were immersed in 1 mM EdU for three days and analysed at 30 days after the EdU pulse (t30) (B-D) or at 0 days after the EdU pulse (t0) (G-H). Adult myenteric preparations were then processed to detect EdU incorporation and immunostain for HuC/D plus a neuronal subpopulation marker. **(B-D)** EdU incorporation is detected in HuC/D^+^Calretenin^+^ cholinergic neurons (B, arrow), in HuC/D^+^*nos1*^+^ nitrergic neurons (C, arrow), and HuC/D^+^5-HT^+^ serotonergic neurons, D, arrow). **(E)** The proportion of EdU labelled neurons at t30 from each neuronal subpopulation (mean ± SD): Calretinin^+^ cholinergic neurons (19% ± 5.6), *nos1*^+^ nitrergic neurons (43% ± 16) and 5-HT^+^ serotonergic neurons (7.3% ± 8.2). **(F)** Proportion of a given neuronal subtype population labelled with EdU at t30 (mean ± SD): Calretinin^+^ cholinergic neurons (0.39% ± 0.36), *nos1*^+^ nitrergic neurons (0.38% ± 0.063) and 5-HT^+^ serotonergic neurons (0.57% ± 0.62). In E and F, dots represent distinct animals: n=5 for analysis of serotonergic or cholinergic neurons and n=3 for analysis of nitrergic neurons. **(G-H)** EdU incorporation is detected at t0 in rare cells that are *etv1*^+^Hu+ (G, arrow) or *bnc2*^+^Hu+ (H, arrow). **(I)** In adult *Gt(foxd3-Cherry)* transgenic myenteric populations, Cherry expression (red, arrow), which labels ENS glia and neuronal progenitors, is observed in both *etv1*^+^*nos1*^+^ (grey arrows) and *etv1*^+^*nos1*^-^ cells (white arrow). **(J)** In adult *Gt(foxd3-Cherry)* transgenic, overlapping *gata3* and *chata* expression is detected in Cherry^+^ cells (white arrow). Images in B-D, G-J are max projections of short confocal stacks, with 50µm scale bar shown in first panels.

### Shared mechanisms of ENS neurogenesis during development and adulthood

To explore whether ENS neurogenesis in adult zebrafish is mechanistically analogous to that during development, we first reanalysed ENS cells from published scRNA-seq data of 2, 3 and 5dpf zebrafish (Howard et al. 2021) (Saunders et al. 2019) (Suppl. Fig. 6A, B, Suppl. Fig 7A, B, Suppl. Table 4) (see also Materials and Methods). UMAP representation identified overlapping stages of ENS lineage differentiation, from undifferentiated neural crest cells (expressing *sox10* and *foxd3*), to committed neuronal progenitors (*ascl1a*) and neurons (*elavl3*), including distinct neuronal subpopulations (Fig. 5A, B, Suppl. Fig. 7C, D, F, G, I-L). Further Slingshot analysis (Street et al. 2018) identified differentiation trajectories that terminated in clusters of cholinergic, adult cluster 7-like, nitrergic and serotonergic neurons expressing the transcription factors *gata3*, *pbx1*, *ebf1a* and *bnc2*, respectively (Fig. 5C-D, Suppl. Fig. 7I-L, O-R). Expression of these transcription factors (and *etv1*) extends into the *ascl1a*^+^ domain of the UMAP, suggesting roles in neuronal subtype differentiation, consistent with their expression in the larval ENS prior to mature marker expression (Fig. 5A, Suppl. Fig. 7G, N-R, Suppl. Fig. 8A-D). Interestingly, our gene expression analysis identified cells expressing both *etv1* and *tph1b* (Suppl. Fig. 8E), suggesting that during early phases of differentiation, neurons may transition through a common nitrergic-serotonergic state, a concept consistent with the presence of overlapping domains of *tph1b*, *ebf1a*, *nos1* and *etv1* expression observed in the larval UMAP (Supp. Fig. 7 J, L, N, P). Finally, we observed that similar to our observations in the adult ENS, *scn4ab* transcripts were distributed throughout the non-neuronal (*sox10*-expressing) domain of the UMAP and also overlapped with the *ascl1a* and *her4* paralog genes, expression features validated in larval zebrafish (Fig. 5A, Suppl. Fig. 7 C, E, G, H, Suppl. Fig. 8F-H).

**Fig. 5.**
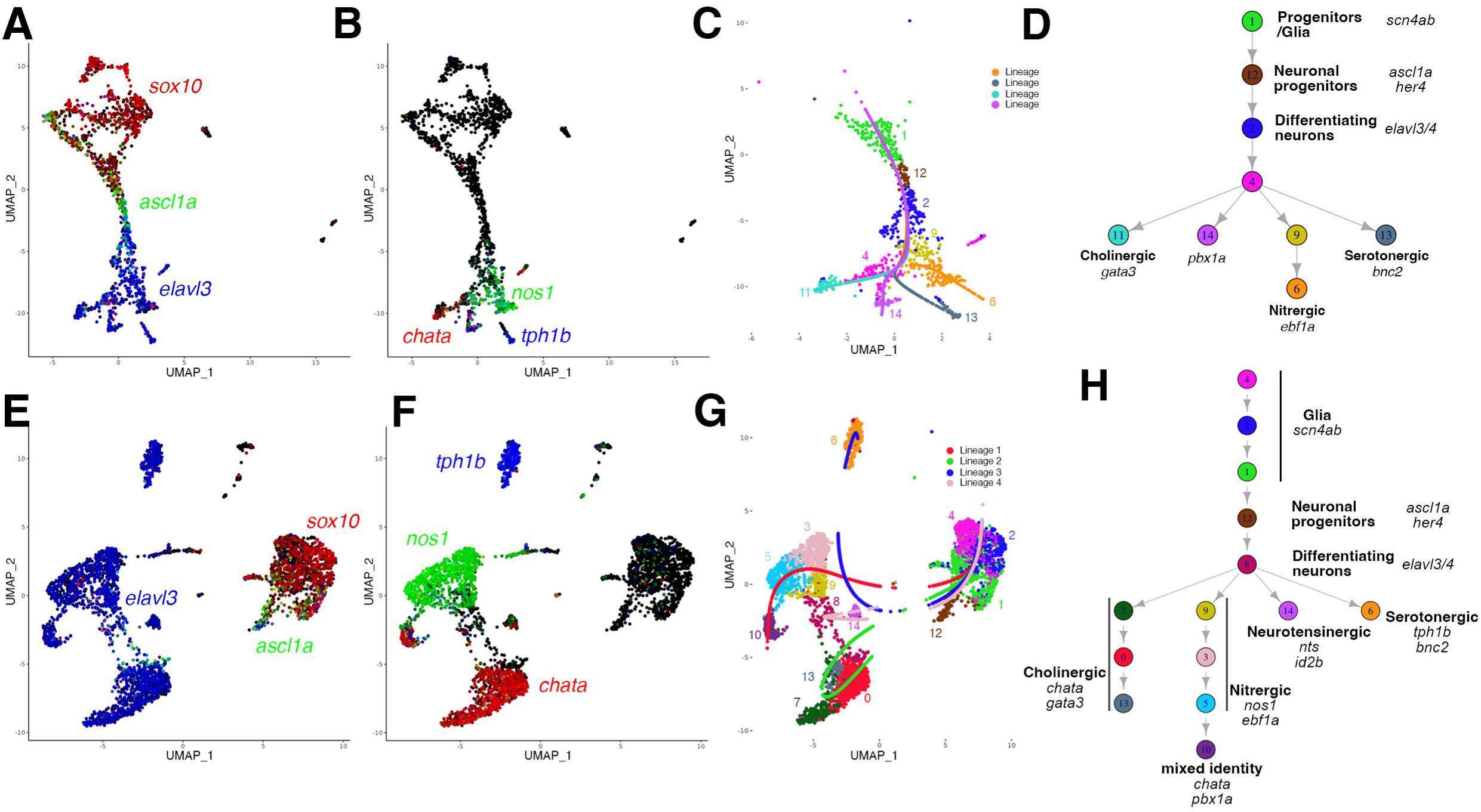
Analysis of larval, juvenile and adult single-cell resolution RNA-seq datasets reveals consistent features of neurogenesis from larval to adult stages. **(A-D)** Re-analysis of single cell resolution RNA-seq data from published 2dpf, 3dpf and 5dpf larval sc/snRNA-seq datasets creates a larval ENS single-cell resolution dataset (see Suppl. Fig. 6 and 7). **(A-B)** UMAP of larval sn/sc-RNA data (see Suppl. Fig. 7A) overlaid with log normalised gene expression in individual cells of neural progenitor marker *sox10* (red), neuronal progenitor marker *ascl1a* (green) and neuron marker *elavl3* (blue) **(A)** or cholinergic neuron marker *chata* (red), nitrergic neuron marker *nos1* (green) and serotonergic neuron marker *tph1b* (blue) **(B)**. **(C)** Pseudotime trajectories for larval ENS clusters (clusters 1,2,4,6,9,10,12,13,14 from Supp. Fig. 7A) inferred by Slingshot are depicted on the UMAP. The UMAP is coloured by cluster. **(D)** Lineage tree from Slingshot analysis in C depicting the trajectory endpoints in cluster 11 (containing *gata3*-expressing cholinergic neurons), in cluster 14 (containing *pbx1a*-expressing neurons), cluster 6 (containing *ebf1a*-expressing nitrergic neurons) and cluster 13 (containing *bnc2*-expressing serotonergic neurons). **(E-H)** Combining the larval ENS sc/snRNA-seq data with juvenile ENS snRNA-seq data (Suppl. Fig. 9) and adult ENS snRNA-seq data (Fig. 1) generates a cross-stage ENS single cell resolution RNA-seq dataset (Suppl. Fig. 10). **(E-F)** UMAP of combined data overlaid with log normalised gene expression in individual cells of neural progenitor marker *sox10* (red), neuronal progenitor marker *ascl1a* (green) and neuron marker *elavl3* (blue) (**E**) or neuronal subpopulation markers *chata* (cholinergic, red), *nos1* (nitrergic, green) and *tph1b* (serotonergic, blue) (**F**). **(G)** Slingshot analysis of the combined data to infer pseudotime and cell lineages identifies 4 trajectories, which are overlaid onto the UMAP of the combined data, with Seurat clusters identified. **(H)** Lineage tree from Slingshot analysis in G, annotated to define the key gene expression characteristics of each Seurat cluster and their inferred identities.

Reasoning that an ENS transcriptomic dataset from juvenile animals would bridge potential gaps between larval and adult timepoints and thus facilitate the direct comparison between the two stages, we performed snRNA-seq from Cherry^+^ cells isolated from the gut of 1 month old *Tg(sox10:Cre;Cherry)* zebrafish. The juvenile ENS dataset contains an abundance of glia and neurons and shows overall similarity to the transcriptome of the adult ENS (Suppl. Fig. 9). This data indicated that the subtype composition and organisation of the ENS in adult zebrafish is established within the first month after fertilisation.

Combining sc/snRNA-seq data from larvae, juvenile and adult ENS cells resulted in 18 clusters of ENS glia/progenitors (*sox10*^+^), neuronal progenitors (*ascl1a*^+^) and neurons (*elavl3*^+^), which contained cells from all stages (Fig. 5E-F, Suppl. Fig. 10A-C, F, I, J). To further analyse the combined ENS dataset, we used 20 gene modules generated by ANTLER (Delile et al. 2019) to order and connect differentiating cell populations and create a lineage tree represented by a gradient on the UMAP display (Suppl. Fig. 11A, B) (see also Materials and Methods). This analysis positions the *ascl1a*^+^ cluster (12) between the *sox10*^+^ (progenitors) and the *elavl3*^+^ (neurons) regions of the trajectory, with this population present in cells from all stages (Fig. 5G, Suppl. Fig. 10E, F, I, J). In addition to *ascl1a*, cluster 12 also expresses *her4* paralogs (*her4.1*, *her4.2*, *her4.2.1*, *her4*), the transcription factor *eya1*, the Notch ligand *dla* (Suppl. Fig. 10K, Suppl. Table 5) and is enriched for Notch signalling pathway GO terms (Suppl. Fig. 10D, p=0.0473), consistent with our previous findings that Notch signalling is a regulator of neurogenesis in the zebrafish ENS (Fig 3I) (McCallum et al. 2020). Slingshot analysis of the combined datasets identified 4 trajectories originating from the compact region of glia/progenitor (*sox10*^+^) clusters and ending in cell clusters expressing mature neuronal subpopulation-defining genes such as *gata3* and *chata* (cholinergic, cluster 13), *ebf1a* and *nos1* (nitrergic, cluster 5), *nts* and *id2b* (neurotensinergic, cluster 14) and *tbp1b* and *bnc2* (serotonergic, cluster 6) (Fig. 5E-H, Suppl. Fig. 10 F, L, M, O, R, S, U, Supplemental Table 5). Interestingly, the *alk* and *pbx1a* expressing neurons (cluster 10) are located at the end of the nitrergic branch (Fig. 5G, H, Suppl. Fig. 10N, T). This positioning of *pbx3b* and *pbx1a*-expressing cells (see also Suppl. Table 5) is strikingly similar to the observations in mouse, in which *Pbx3*-expressing ENC12 neurons are found at the end of the *Nos1-*expressing branch A trajectory (Morarach et al. 2021). Taken together, integrative analysis of transcriptomic datasets from the larval, juvenile and adult zebrafish ENS highlights the shared features of the neurogenic process through developmental time.

### Shared and divergent features in the vertebrate ENS

#### Comparing mammalian and zebrafish ENS neurons

Single-cell RNA-sequencing methods have been used to delineate the transcriptional diversity of ENS neuron and glial cell populations of the mammalian gut and the differentiation trajectories they follow during development (Sharkey and Mawe 2023). To uncover evolutionarily conserved rules that govern the molecular diversity and subtype specification of ENS neurons and glial cells, we compared the transcriptional profiles of teleost and mammalian ENS lineages. To do this, we performed a Harmony integration (Korsunsky et al. 2019) of our current adult zebrafish ENS snRNA-seq data with published sc/sn-RNA-seq datasets from the mouse and human ENS (Drokhlyansky et al. 2020) (Regev Lab); (Morarach et al. 2021) (Marklund Lab); (May-Zhang et al. 2021) (Southard-Smith Lab)), using metagenes to unify gene expression across species (see Methods). Of the approximately 40,000 ENS cells of the integrated dataset, 14% were contributed by 5-week-old mouse small intestine (Morarach et al. 2021), 73% by adult mouse duodenum, ileum and colon (Drokhlyansky et al. 2020; May-Zhang et al. 2021), 8% by adult human colon (Drokhlyansky et al. 2020) and 5% by adult zebrafish gut (this study) (Fig. 6A, B). Cells of the combined datasets were distributed into 16 clusters on the integrated UMAP. Despite integrating sequencing data from the ENS of different segments of the gut of species separated by 450 MY of evolution, and generated in different laboratories, we observed good alignment of neuronal and glial cells (Fig. 6A, B). Integrated clusters 0-2 and 4-13, 15 composed of neurons, while ENS glial cells were principally grouped together into cluster 3 (Suppl. Fig. 12A, H, U).

**Fig. 6.**
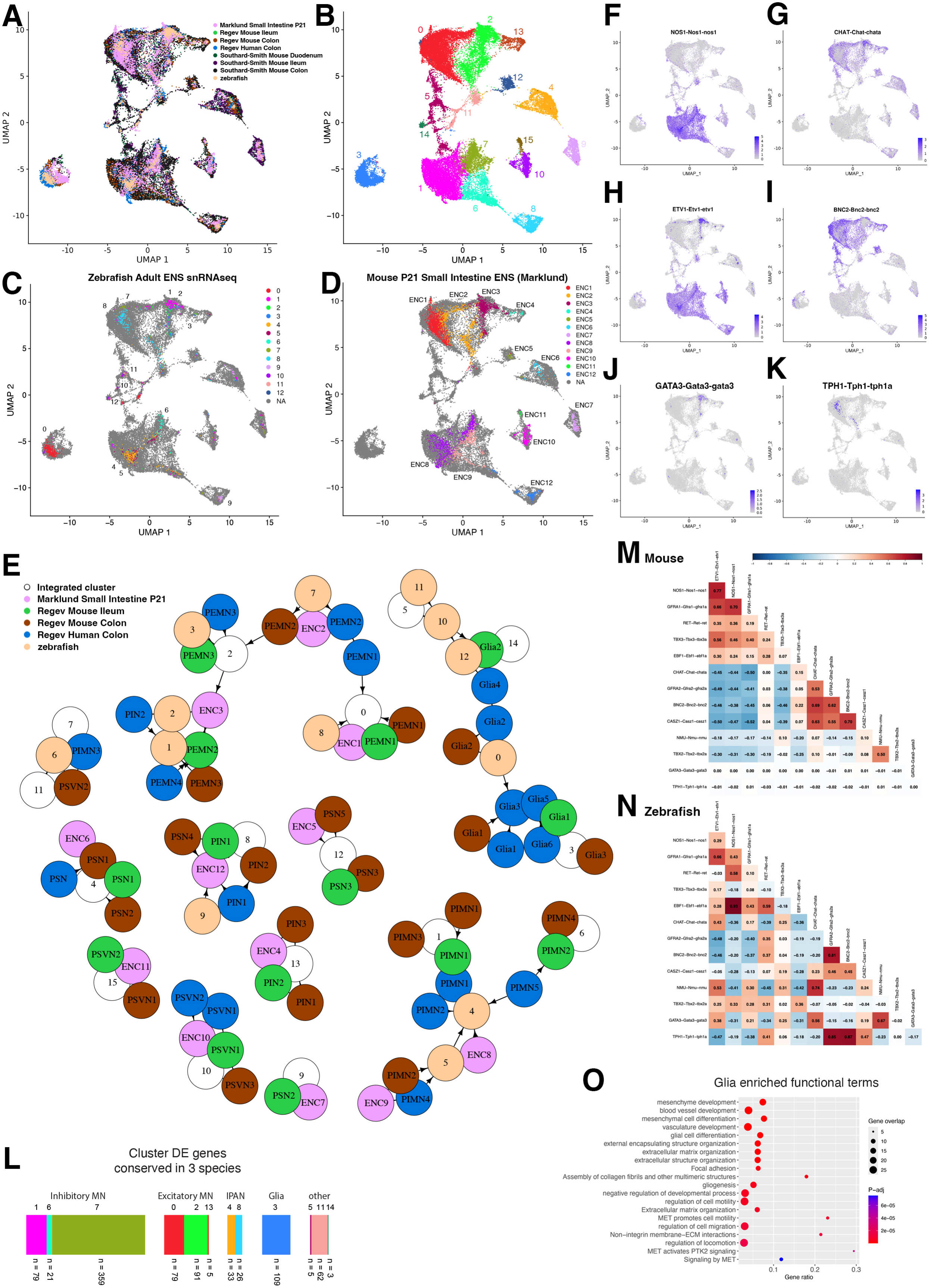
Harmony integration of adult zebrafish ENS snRNA-seq data with published mouse and human scRNA-seq and snRNA-seq data from post-natal or adult ENS neurons and glia: post-natal mouse small intestine (Morarach et al. 2021), adult mouse small intestine and colon and adult human colon (Drokhlyansky et al. 2020) and adult mouse small intestine and colon (May-Zhang et al. 2021), hereafter referred to as ‘integrated species ENS’. **(A)** UMAP of integrated species ENS data coloured by dataset of origin. **(B)** UMAP representation of cells and nuclei in the integrated species ENS dataset coloured by cluster. **(C-D)** UMAP representation of integrated species ENS dataset coloured by original dataset cluster annotation: **(C)** adult zebrafish ENS (this study) and **(D)** mouse P21 small intestine (Morarach et al. 2021) (Marklund Lab). See Suppl. Fig. 11 for distribution of cells from other datasets, however cell cluster assignments from the May-Zhang et al. study are not publicly available. **(E)** Graph-based representation of relationships between cluster annotations from the different datasets (see Methods) to describe the transcriptional similarities between the annotated neuronal clusters from the separate mammalian studies, as well as their relationships to zebrafish neuronal populations. **(F-K)** Integrated species UMAP coloured by SCTransform normalised metagene expression for the following metagenes (human gene cited here): **(F)** *NOS1*, **(G)** *CHAT*, **(H)** *ETV1*, **(I)** *BNC2*, **(J)** *GATA3*, **(K)** *TPH1*. **(L)** Stacked bar chart showing the number of cluster markers shared by all three species (zebrafish, mouse, human) (n = number of shared genes) (data in Suppl. Table 7). Based on gene expression profiles, clusters have been assigned generalised prospective identities: inhibitory motor neurons (MN) (clusters1, 6, 7), excitatory MN (clusters 0, 2, 13), IPANs (clusters 4, 8), glia (cluster 3) and ‘other’ (clusters 5, 11, 14). Cells in *ELAVL3*-expressing clusters 9, 10, 12 and 15 (see Suppl. Fig 11G) show no genes shared across 3 species. **(M-N)** Heatmaps showing correlations between the expression of pairs of metagenes for the published mouse datasets **(M)** or the adult zebrafish dataset from this study **(N)**. **(O)** Dot plot showing GO terms overrepresented among marker genes shared by glial cells from the mouse, zebrafish and human datasets. Dot size indicates the overlap for each term, and gene ratio indicates the fraction of genes in each term.

The contribution of neurons and glial cells from human, mouse and zebrafish ENS to each of the integrated clusters is shown in Fig. 6C, D, Suppl. Fig. 12B-G. We also used a graph-based representation to visualise transcriptional similarities between species-specific clusters, providing alignments of the annotated clusters from the separate mammalian studies, and their relationships to zebrafish populations (see Methods and Fig. 6E).

Consistent with the cardinal subdivision of ENS neurons to cholinergic and nitrergic subtypes, we observed expression of the *NOS1*-*Nos1*-*nos1* and *CHAT*-*Chat*-*chata* metagenes in two largely non-overlapping domains of the integrated UMAP (Fig. 6F, G). Smaller regions of the UMAP were defined by the *NMU*-*Nmu*-*nmu* and *PBX3*-*Pbx3*-*Pbx3b* metagenes, which included various subtypes of sensory neurons (IPANS) and interneurons, respectively (Suppl. Fig. 12D, G, I, M). Zebrafish enteric neurons contributed to several integrated clusters. The majority of *chata*^+^ neurons (zebrafish clusters 1-3) were assigned to the integrated cluster 2 in the *CHAT*-*Chat*-*chata* metagene domain of the UMAP, which is dominated by specific subsets of mouse and human excitatory ENS neurons (i.e. ENC3 and PEMN4, respectively) (Fig. 6B-E, G, Suppl. Fig. 12G). Zebrafish cluster 7 was also part of the *CHAT*-*Chat*-*chata* metagene domain (integrated cluster 0), indicating that the cholinergic profile of this cluster influences its association with excitatory ENS neuron populations (i.e. ENC1 and PEMN1) (Fig. 6B-E, G, Suppl. Fig. 12G).

Surprisingly, integrated cluster 0 also included the *tph1*^+^*chata*^-^ zebrafish cluster 8 (Fig. 6B, C, E, K), suggesting that shared transcription factors and signalling pathways between these clusters drive common gene expression programs. In support of this idea, we found that the highly correlated gene set *BNC2-CASZ1-GFRA2* (Virtanen et al. 2024) was associated with both *CHAT* expression in the mammalian ENS and *TPH1* expression in the teleost ENS (Fig. 6M, N).

As expected, zebrafish nitrergic clusters 4, 5 and 6 (Fig. 1A, B) were localised within the *NOS1*-*Nos1*-*nos1* metagene domain of the UMAP (integrated clusters 1, 6, and 7: Fig. 6C, F), which is dominated by mammalian inhibitory motor neurons (i.e. ENC8/9, PIMN1/2), sharing a high number of cluster-specific markers across the three species (Fig. 6D, E, L, Suppl. Fig. 12E-G). In mammalian nitrergic ENS neuron populations, expression of *NOS* correlates with *ETV1*, *RET* and its co-receptor *GFRA1*, and the transcription factors *TBX3* and *EBF1* (Drokhlyansky et al. 2020; Morarach et al. 2021; Virtanen et al. 2024; Wright et al. 2021) (Fig. 6M). Although in zebrafish *EBF1* (*ebf1a*) maintains its strong correlation with the nitrergic *NOS1*-*ETV1*-*GFRA1* gene set, *ETV1* and *GFRA1* (*gfra1a*) correlate with both the *NOS* and *CHAT* neurochemical phenotypes (Fig. 6N). Thus, while particular modules show evolutionarily conserved asssociations (i.e. *ETV1*-*GFRA1*-*TBX2* and *BNC2*-*GFRA2*), they do not exclusively associate with a particular neurochemical type (Fig. 6M,N), indicating deployment of gene sets as functional modules independent of a particular neurochemical/neurofunctional output.

Finally, integrated cluster 8 was dominated by putative interneurons from the mammalian small intestine and colon (i.e. ENC12 and *PIN1*) and included *nts^+^* zebrafish cluster 9 cells, suggesting that these teleost neurotensinergic neurons represent interneurons (Fig. 6C, D, E; Suppl. Fig. 12E, G, N). Noticeably, several integrated clusters had smaller contributions from zebrafish ENS neurons. For example, integrated cluster 4 includes primarily/exclusively mammalian sensory neurons (IPANs, PSVNs) (i.e. ENC6 and PSN1/2, Suppl. Fig. 6 B, D, E, Suppl. Fig. 12 E, G) and is associated with the *NMU*-*Nmu*-*nmu* metagene (Fig. 9E, Suppl. Fig. 12I). However, in zebrafish, *nmu* is expressed widely by *chata^+^* neurons (Fig. 6N, Suppl. Fig 2D), suggesting that in the ENS of teleosts, sensory neurons do not constitute a transcriptionally distinct neuronal subtype, but are part of the cholinergic neuronal subpopulation. We also note that integrated clusters 12 and 15 have smaller contributions from zebrafish ENS neurons. These smaller clusters include ENS neuron subtypes that in mammals are primarily located in the submucosal plexus (i.e. ENC5, ENC11) (Li et al. 2025). We suggest therefore that given the lack of a submucosal plexus in the zebrafish gut, these neuronal subtypes are rare in this species.

#### Comparing mammalian and zebrafish glia

Based on immunohistochemistry, morphology and location within the gut wall, mammalian and zebrafish EGCs have been subdivided into four subtypes (Boesmans et al. 2021; McCallum et al. 2020). snRNA-seq experiments have identified 2 to 9 subtypes of ENS glia (Drokhlyansky et al. 2020; Guyer et al. 2023; Laddach et al. 2023), which have yet to be aligned with these previously characterised ENS glial features.

In our integrated dataset, glia from mouse, human and zebrafish cluster together in cluster 3 (Suppl. Table 6, 8; Fig 6A-B, E, Suppl. Fig. 12B). Although glia have been annotated in only some of the included mammalian studies (Drokhlyansky et al. 2020), expression of the glial markers *SOX10*, *FOXD3* and *S100B* are detected in mammalian cells of integrated cluster 3 (Suppl. Fig. 12E-G, U, V, Z), with SOX10 appearing as a cluster defining gene in all three species (Suppl. Table 7). Markers such as S100B and GFAP were not universal across species (Suppl. Table 7), as zebrafish glia do not express these markers (Fig2A)(McCallum et al. 2020).

We also note that the HES5-Hes5-her12 metagene (which contains eight zebrafish HES5 orthologues, including *her4.3* and other paralogous genes) is not broadly expressed and appears to only be represented by zebrafish cells (Suppl. Fig. 12W). Examining genes that are conserved across vertebrate glia populations, our analysis highlights common expression of *SOX10*, *ERBB3*, *ITGB4*, *NOTCH1/2* and *TGFBR2* (Suppl. Table 7). Glia-enriched functional terms for integrated cluster 3 include gliogenesis and glia cell differentiation, as might be expected, but also include multiple terms associated with the extracellular matrix (ECM) and related processes (i.e. cell motility and migration) (Figure 6O). We note that these genes have all been highlighted as markers of mammalian progenitors/glia and *in vitro* proliferating cells and are not reflective of mature mammalian glial properties, such as immune function and inflammatory responses (Guyer et al. 2023; Laddach et al. 2023). This finding is consistent with a dominant neural progenitor function in zebrafish ENS glia (McCallum et al. 2020).

## Discussion

Here we provide a systematic characterisation of the gene expression profile of ENS neurons and glial cells in juvenile and adult zebrafish at steady state. We demonstrate that all major neuronal and glial subsets identified in adult (5-month-old) animals have been established already in juvenile zebrafish (4-week-old). At these stages, zebrafish ENS neurons are divided into 5 cardinal subtypes, namely cholinergic (contiguous clusters 1-3), nitrergic (contiguous clusters 4-6), *chata*^+^*alk*^+^ (cluster 7), serotonergic (cluster 8) and neurotensinergic (cluster 9), which can be identified by their unique neurochemical profile and transcription factor code (Fig. 1A-C).

Similar to observations in the mammalian ENS (Drokhlyansky et al. 2020; Guyer et al. 2023; May-Zhang et al. 2021; Morarach et al. 2021; Wright et al. 2021; Zeisel et al. 2018), the complements of cholinergic and nitrergic neurons were represented by several contiguous clusters, suggesting that these major neurochemical subtypes encompass neurons with dynamic and interchangeable transcriptional profiles that correspond to discrete functional states. One of the most dramatic compositional features of ENS neurons, which extends earlier immunostaining experiments in larval and adult zebrafish ENS (Uyttebroek et al. 2010; Uyttebroek et al. 2013) and scRNA-seq analysis of the larval ENS (Li, Gehring, and Bronner 2025; Kuil et al. 2023), is the relatively large percentage of serotonergic neurons in comparison to mammals. 5-HT producing neurons are an ancient cell type with key roles in gastrointestinal function. In *C. elegans*, serotonin producing neurons respond to food signals to regulate peristalsis of the pharynx and feeding (Song and Avery 2012). Interestingly, in the ENS of the sea lamprey, a basal jawless vertebrate, serotonergic neurons represent approximately one third of all neurons (Edens, Lin, and Bronner 2025). These observations may suggest that during vertebrate evolution, the number of 5-HT neurons has been drastically reduced, with only a small fraction of 5-HT expressing neurons remaining in the mammalian gut. Nevertheless, loss of ENS serotonin production in *Tph2* mutant mice revealed that 5-HT^+^ neurons are required for normal gastrointestinal motility and the development and survival of major ENS subpopulations (Israelyan et al. 2019; Li et al. 2011). Future studies will be required to determine whether the increased abundance of serotonergic neurons in zebrafish is associated with more prominent roles of this neuronal subtype in the regulation of intestinal physiology in teleosts.

ENS neuron-derived neuropeptides play central roles in the regulation of intestinal motility, epithelial secretion, blood flow and gut immunity in mammals (Sharkey and Mawe 2023) and many of these neuropeptides are also produced by zebrafish ENS neurons. However, the expression profiles of the shared neuropeptides are not aligned well between mammalian and teleost species. For example, while in the mammalian ENS Vasoactive intestinal peptide, Vip (*Vip*), is produced by nitrergic inhibitory motor neurons and submucosal neurons (Li et al. 2025; Morarach et al. 2021), in zebrafish, Vip (*vip* and *vipb*) is expressed by both nitrergic and serotonergic neurons. Also, in mammals, Substance P (*Tac1*) expression is restricted to cholinergic ENS neurons (Drokhlyansky et al. 2020; Morarach et al. 2021), while in zebrafish, *tac1* is associated with subsets of nitrergic neurons. Interestingly, while Neuromedin U (*Nmu*) is produced by a distinct cluster of mammalian cholinergic sensory neurons (IPANS) (Drokhlyansky et al. 2020; Morarach et al. 2021), its zebrafish orthologue is widely expressed by all subtypes of cholinergic ENS neurons. Despite the important regulatory roles of Neurotensin (and Neuromedin-N, a product of the same prohormone gene) in gut physiology, there has been only limited description of its mammalian ENS neuron sources (Schultzberg et al. 1980) and no characterisations in mammalian ENS scRNA-seq studies, possible indicators of relative scarcity. However, our experiments indicate an outsized representation of neurotensinergic neurons in the zebrafish ENS and suggest unique or expanded roles of this subtype in teleosts. Other common and subtype defining neuropeptides in the mammalian ENS have either not been revealed in our snRNA-seq of the zebrafish ENS (i.e. NPY - *npy*) or are produced by only a few neurons (i.e. Somatostatin - *sst1*/*2*, CGRP - *calca*/*b*, Enkephalin - *penka* and GRP - *grp*). An interesting area of future studies will be to examine how the divergent expression patterns of neuropeptides in the zebrafish ENS relate to distinct organisation of the ENS (i.e. lack of conspicuous ganglia, absence of submucosal neurons), differences in immune cell circuitry and divergent gastrointestinal physiology dictated by habitat and feeding differences.

Our transcriptome-wide, cross-species integration analysis of the mature ENS revealed instructive similarities and disparities between teleost and mammalian ENS neurons. The majority of zebrafish cholinergic neurons (clusters 1-3) were part of a single integrated cluster 2, indicating that teleost *chata*^+^ neurons exhibit less transcriptional variation relative to their mammalian counterparts. Surprisingly, the *chata^-^* serotonergic cluster of zebrafish ENS was part of the integrated cholinergic cluster 0. We suggest that their UMAP co-localisation is driven by shared components of signalling and transcription factor codes, such as *Gfra2* and *Bnc*2 genes and their targets (Fig. 6M, N). In contrast to cholinergic neurons, zebrafish nitrergic neurons appear to populate all integrated NOS^+^ clusters. In particular, zebrafish nitrergic clusters 4/5 and 6 are included mainly in the integrated clusters 1 and 7, respectively, suggesting functional similarities between the corresponding mammalian and teleost clusters. Interestingly, integrated nitrergic clusters (and particularly neurons contributing to integrated cluster 7) exhibit the highest number of marker genes that are conserved between species. Since these integrated clusters represent the populations of inhibitory motor neurons in the three species, we suggest that the observed conservation of gene expression highlights their fundamental role in intestinal smooth muscle relaxation, an essential prerequisite for the generation of complex motility programs of the intestine.

Despite numerous ENS transcriptome datasets being analysed for sub-type specific signalling molecules and transcription factors, limited functional links have been made between such genes and the emergence of distinct ENS neuronal subpopulations during development. Mouse mutant analysis showed that the transcription factors *Sox6*, *Tbx3* and *Pbx3* are required, respectively, for the development of gastric TH^+^ neurons, nitrergic neurons and the post-mitotic transition of ENC8/9 (*Nos*^+^) to ENC12 (*Calb1*^+^) neurons (Memic et al. 2018; Morarach et al. 2021; Wright et al. 2021). In zebrafish, transient CRISPR/Cas9 mediated gene knock-out screens have been specifically used to identify roles for transcription factors in the formation of ENS lineages during larval stages (Davidson et al. 2025; Huang et al. 2025; Li, Gehring, and Bronner 2025; Moreno-Campos, Mummaneni, and Uribe 2025). Notably, Li and colleagues demonstrated that *ebf1a*, *gata3*, and *satb2* are required for normal nitrergic, cholinergic and serotonergic ENS neuron development, respectively, with affected larvae showing significant reductions in the number of the respective neuronal populations (Li, Gehring, and Bronner 2025). The profiles of juvenile and adult zebrafish ENS neurons we have generated establishes clear ‘end points’ for understanding neurodevelopmental trajectories, including the roles of a host of new transcription factors associated with neuronal subpopulations. By integrating adult, juvenile and larval datasets we offer an enriched model of lineage diversification, providing foundation for future functional studies. Moreover, our cross-species analysis identifies transcription factors that have evolutionarily conserved cell population-specific associations, as seen with *EBF1*/*Ebf1*/*ebf1a* in nitrergic neurons, providing further basis for identifying genes for functional investigations.

Other, evolutionarily divergent associations we have identified, such as *ETV1* and *BNC2* distinguishing nitrergic vs. cholinergic identity in mammals and *etv1* and *bnc2* delineating nitrergic/cholinergic vs. serotonergic identity in zebrafish, challenge overly simplistic models, however. Nevertheless, these examples offer opportunities to explore whether entire gene sets (i.e. GFRA2-BNC2 and GFRA1-ETV1) are co-opted in modular form to generate lineage diversity.

In mammals, EGCs constitute a quiescent cell population, which, in addition to their canonical neuroprotective and neuroregulatory roles, make critical contributions to tissue homeostasis and immunity (Sharkey and Mawe 2023). Yet despite being fully integrated into the tissue landscape of the adult gut, mouse EGCs preserve the neurogenic potential of early ENS progenitors, as highlight by their ability to give rise to different types of ENS neurons following tissue dissociation and culture (Laddach et al. 2023). Although it is a matter of debate whether mammalian EGCs can give rise to neurons *in vivo* at steady state (Virtanen, Garton, and Andressoo 2022), we previously demonstrated that their zebrafish counterparts can enter the cell cycle and generate neurons constitutively throughout life (McCallum et al. 2020). Extending our earlier findings, we present here a high-resolution characterisation of the transcriptome of zebrafish EGCs at steady state and define sequential molecular steps along their neurogenic differentiation trajectory. More specifically, we demonstrate that the EGC population of the adult zebrafish ENS can be subclustered into molecularly distinct, albeit likely interchangeable, subtypes. Among these, is a subpopulation of glial cells expressing cell cycle markers and we hypothesise that a subset of them proceeds to an irreversible neurogenic commitment state and differentiate to neurons. In particular, by comparing the expression of transgenic fluorescent reporters marking glial cells and their transitional states ((*Tg(her4.3:EGFP)* and *Gt(foxd3-mCherry*)) with gene markers of neuronal commitment and differentiation (*ascl1a*, *her4*, HuC/D), we identified putative steps along neurogenic trajectory of zebrafish EGCs in steady state. Importantly, we demonstrate that adult EGCs give rise to all major classes of ENS neurons, further supporting the idea that similar trajectories of neurogenic differentiation occur at developmental and adult stages.

Our transcriptomic analysis has identified novel gene markers of EGCs in zebrafish. Among these are *scn4ab* and *itgb4*, which encode members of the families of voltage-gated sodium channels (VGSCs) and integrin subunits, respectively. Both markers are expressed widely in the population of ENS glial cells, relative to the developmental transcription factors that commonly described (*sox10*, *foxd3*). Interestingly, members of both gene families (VGSC, integrins) are also expressed widely in mammalian EGCs; in the case of *itgb4*, *ITGB4* and *Itgb4* are both represented as integrated cluster 3 marker genes, and in the case of *scn4ab*, mammalian glia express the mammal-specific VGSC member *Scn7a* (Widmark et al. 2011), which functions as a sensor of extracellular Na^+^ concentration. In mice, *Scn7a* is upregulated as glial cells acquire their mature cell state and rapidly downregulated as cultured EGCs lose their homeostatic profile and initiate their neurogenic trajectory (Laddach et al. 2023). In that respect, it is interesting that *scn4ab* appears to be expressed by both homeostatic mature glial cells as well as ENS progenitor cells. We hypothesize that VGSCs have fundamental roles in EGCs of teleosts and mammals and that the expression of *scn4ab* in the larval ENS progenitors reflects their additional role as glial cells that provide support to nascent neural circuits.

The same studies that highlighted the neuroprotective function of neuronal 5-HT also revealed its roles in promoting proliferation and neurogenesis of ENS progenitor populations (reviewed in (Terry and Margolis 2017). Mice deficient or lacking in neuronally produced serotonin exhibit severe reductions in ENS neuron numbers (Liu et al. 2009; Margolis et al. 2016) and serotonin receptor agonists promote proliferation and neurogenesis of ENS progenitor cells both in culture and following progenitor cell transplantation *in vivo* (Hotta et al. 2016). Moreover, colitis models exhibit increased glia proliferation and neurogenesis, which can be inhibited by 5-HT antagonism (Belkind-Gerson et al. 2015). Our previous work highlighted that adult zebrafish ENS glial cells are abundantly proliferative and neurogenic under homeostatic conditions (McCallum et al. 2020), unlike their mammalian counterparts (Virtanen, Garton, and Andressoo 2022). Given the established mitogenic and neurogenic properties of serotonin, we consider the abundance of zebrafish serotonergic neurons and consistent homeostatic neurogenesis from ENS glia to be intriguing parallels.

By exploring the transcriptome of zebrafish ENS during development and maturity and comparing this analysis to mammals, we have highlighted important, conserved features. Demonstrating how the logic underpinning zebrafish ENS development and homeostasis is mechanistically continuous establishes the robustness of the entire system for analysis and sets a groundwork for future use of this popular and powerful model. The identification of conserved features between zebrafish and mammals highlights how these different models can inform and support one another. Yet we suggest that the species differences we have identified hold the greatest potential to uncover important concepts of ENS biology, because they challenge our existing conceptions and models. Several striking differences in adult zebrafish relative to mammals, include differences in transcription factor usage during neuronal lineage diversification, the absence of ENS ganglia, the abundance of serotonergic and neurotensinergic neurons, alternative chemical coding for neurons and the neurogenic nature of adult EGCs. Understanding these differences will illuminate the logic of chemical coding in neural circuits, the function of ENS glia, the function of ENS ganglia and the roles of neurogenic glia. This project will require species-specific experimentation rather than simple extrapolation, for example to elucidate the neurofunctional cell populations comprising the zebrafish ENS.

Fortunately, the cell-type delineating toolkits for such analysis are emerging, for example the transgenic lines highlighted in this study (Suppl. Fig. 3) (see also (Ohno et al. 2021), enabling examination of the contributions of ENS neuronal cell types to organised intestinal motility using live imaging of zebrafish larvae in which specific neuronal populations are ablated or modulated (Heanue et al. 2016; Okamoto and Hatta 2022; Shah et al. 2026). Exploiting the newly identified EGCs markers to develop chemogenetic strategies for study of EGCs will help define their progenitor and tissue regulatory roles. Together, such studies will characterise this relatively simple vertebrate ENS to serve as an example for future comparative studies.

## Materials and Methods

### Animals

All animal experiments were carried out in compliance with the Animals (Scientific Procedures) Act 1986 (UK) and in accordance with the regulatory standards of the UK Home Office (Project Licence PP8468807). Experimental protocols were approved by the local Animal Welfare and Ethical Review Body (AWERB) of the Francis Crick Institute. Zebrafish stocks were maintained (Heanue et al. 2016). Transgenic and mutant lines used were as follows: *Tg(−4725sox10:Cre;βactin-LoxP-STOP-LoxP-hmgb1-mCherry)* transgenic fish (referred to hereafter as *Tg(sox10:Cre;Cherry)*) (McCallum et al. 2020), *Tg(her4.3:EGFP)* (Yeo et al., 1997), *Tg(SAGFF234A; UAS:mmCherry))* (McCallum et al., 2020), *Tg(SAGFF217B; UAS:mmCherry)* (McCallum et al. 2020), *Gt*(*foxd3-mcherry*)*^ct110aR^* (Hochgreb-Hagele and Bronner 2013), *TgBAC(chata:GAL40VP16^mpn20^; UAS:Dendra-kras)* (Forster et al. 2017). Genotyping of all lines was conducted by visual screening for the lines’ distinct, previously described fluorescent expression patterns.

### Immunohistochemistry

Fluorescent immunohistochemistry on whole-mount adult intestines was performed as previously described (McCallum et al., 2020). Primary antibodies used were as follows: HuC/D (mouse, ThermoFisher A21272, 1:200), mCherry (goat, Antibodies online, ABIN1440057, 1:500), GFP (chick, Abcam ab13970, 1:500), 5-HT (rabbit, 2B Scientific 20080, 1:1000), Sox10 (rabbit, Genetex GTX128374, 1:200), Calretenin (goat, Swant CG1, 1:200), Dendra (OriGene TA180094, 1:500) and appropriate secondary antibodies conjugated to AlexaFluor 405, 488, 568 and 647 were used for visualisation (Molecular Probes). Samples processed for EdU staining were developed after immunohistochemistry, as described above.

### Fluorescence *in situ* hybridization

#### Tissue preparation

Adult zebrafish gut myenteric preparations were prepared essentially as described (McCallum et al. 2020; Obata et al. 2022). Briefly, guts were dissected and cut along their length, then pinned to a silguard plate, immersed in HBSS (ThermoFisher 14170088) containing 20 mM EDTA and 1% penicillin/streptomycin (ThermoFisher, 15140122), then left for 20–25 min at room temperature to detach the epithelia layer. Tissues were washed several times in PBS (ThermoFisher 14190094), the epithelia was manually teased away with forceps. After washing in PBS, 4% PFA was added to the plate with pinned tissue to fix overnight at 4 °C. Larval zebrafish were fixed overnight at 4 °C prior to fluorescence RNA *in situ* hybridization by one of the two methods described below.

#### Fluorescence RNA in situ hybridization using RNAscope reagents

Fluorescence *in situ* hybridization was performed using the Advanced Cell Diagnostics RNAscope™ Multiplex Fluorescent V2 Assay (ACD # 323110), according to manufacturer’s specification and with necessary V2 modifications to the method previously described (McCallum et al. 2020; Obata et al. 2022) or using a hybridisation chain reaction protocol essentially as described (Ibarra-Garcia-Padilla et al. 2021). For RNAscope, tissue was washed in PBS, treated with hydrogen peroxide for 10 minutes, washed in PBS, dehydrated through an ethanol series and then incubated with RNAscope Protease III for 30 min. Tissue was incubated overnight at 40°C in a HybeOven with customized or catalogue probes (*nos1*, *etv1*, *ebf1a*, *chata*, *gata3*, *pbx1a*, *nts*, *bnc2*, *id2b*, *scn4ab*, *itgb4*, *her4.3*, *ascl1a*). The tissue was washed and incubated with successive amplification reagents (AMP1 for 30 minutes, washed, incubated with AMP2 for 30 minutes, washed, incubated with AMP3 for 15 minutes) before incubating with an HRP reagent specific for the correct probe channel (i.e. HRP-C1, -C2 or -C3) for 15 minutes, washed, and then incubated with the desired Opal dye (520, 570 or 650). This tissue is then incubated with HRP blocker solution, with the process repeated to detect any additional probes. Samples were then washed and mounted directly onto Superfrost Plus slides (ThermoFisher Scientific #10149870) with Vectashield Mounting Media without DAPI (VectorLabs H1000).

#### Fluorescence RNA in situ hybridization using hybridization chain reaction (HCR) methods

RNA in situ hybridization was performed using HCR using custom probes for *nos1*, *etv1*, *chata*, *gata3*, *tph1b*, *ascl1*, *scn4ab* and *foxd3* (Molecular Instruments) essentially as described (Ibarra-Garcia-Padilla et al. 2021). Briefly, samples were washed in PBST (PBS with 0.1% Tween20), permeabilized in acetone for 12 minutes at −20°C, washed in PBS and then incubated with 10μg/mL Proteinase K in PBST at room temperature with no agitation for 23 min (50hpf larvae), 30 min (72hpf larvae), 40 min (96 hpf larvae) and 30 min (adult myenteric preparations).

Samples were washed and post-fixed in 4%PFA for 20 minutes and washed again before being pre-hybridised in warm hybridisation buffer at 37°C. Hybridisation buffer containing probes was warmed to 37 °C for 15 minutes before incubating with samples at 37 °C overnight. Samples were washed: 4 times 15 minutes in warmed wash buffer at 37 °C, 2 times 5 minutes in 37 °C 1xSSCT (SSC with 0.1% Tween20), and pre-amplified for 30 minutes in room temperature amplification buffer. For HCR signal amplification, appropriate amplifier hairpins for the required B isoform (B1-B4) and wavelength (405, 488, 546 or 647) were snap cooled, and 4μl of each were diluted in 250μL of room temperature amplifier buffer and then incubated with samples overnight at room temperature. Finally, tissue was washed in 1xSSCT 2 times for 5 minutes, 2 for 30 minutes and 1 for 5 minutes and in 1xPBST 3 times for 5 minutes before post-processing for immunohistochemistry and/or EdU detection and then mounting for imaging, as described above.

#### Post-RNA in situ hybridisation fluorescent immunohistochemistry

Some samples were further processed for immunohistochemistry as follows. Tissue was blocked for 2 hours at with PBS containing 1% TritonX and 10% donkey serum, incubated overnight in primary antibodies diluted in block buffer, washed, incubated overnight in appropriate secondary antibodies diluted in block, washed and then mounted directly onto slides, as above. Samples processed for EdU staining were developed after immunohistochemistry, as described below and mounted for imaging, as above.

### EdU labelling and detection

To label proliferative cells, adult (3-month-old) zebrafish were kept for 72 hours in system water containing 1 mM of EdU (0.05% DMSO) at a density of 4 zebrafish/litre. During chase periods (time after EdU removal), adult zebrafish were kept in system water, which was changed every 2–3 days. EdU was developed using the EdU Click-it kit combined with fluorophores Alexa555 or Alexa647 (ThermoFisher C10337 and C10339) or the Click-&-Go EdU 405 imaging kit (Vector Laboratories CCT-1313) following the manufacturer’s instructions.

### Microscopy and Imaging

To capture images, we used an Olympus FV3000 confocal microscope, with standard excitation and emission filters to visualise DAPI, Alexa Fluor 405, AlexaFluor 488, Alexa Fluor 546, Alexa Fluor 568 and Alexa Fluor 647. To clearly identify cells as expressing a marker of interest, orthogonal views were used. Images were processed using Fiji2 and Adobe Photoshop 25.0.0.

### Purification of ENS nuclei from adult and juvenile gut muscularis externa

ENS nuclei were isolated as previously described (McCallum et al. 2020; Obata et al. 2022). Briefly, adult *Tg(sox10:Cre;Cherry)* zebrafish intestines from 5-month-old (adult) or 1-month-old (juvenile) animals were dissected, cut along their length and immersed in HBSS (no calcium, no magnesium, (ThermoFisher 14170088)) containing 20 mM EDTA and 1% Penicillin/Streptomycin (ThermoFisher, 15140122) for 20–25 min at 37 °C until the epithelia cell layer began to detach from the muscularis externa (essentially as described Obata et al., 2022). After several washes in PBS (ThermoFisher 14190094), the tissue was visualized under a dissecting microscope and the muscularis externa was manually detached from any remaining associated epithelial cells, as described (Obata et al. 2022). Muscularis externa tissue was frozen at −80C until ready for nuclei isolation. Pools of gut preparations were used for nuclei isolation as follows. Dounce homogenization was performed in lysis buffer (250 mM sucrose, 25 mM KCl, 5 mM MgCl2, 10 mM Tris buffer with pH8.0, 0.1 mM DTT) containing 0.1% Triton-X, cOmplete EDTA-free protease inhibitor (Sigma-Aldrich) and DAPI. The homogenate was filtered to remove debris and then centrifuged to obtain a pellet containing the muscularis externa nuclei. For flow cytometric analysis, doublet discrimination gating was applied to exclude aggregated nuclei, and intact nuclei were determined by subsequent gating on the area and height of DAPI intensity. Using an Aria Fusion cell sorter, ∼10,000 mCherry^+^ nuclei were collected directly into a tube containing 24ul scRNA-seq buffer (without enzyme) (adult tissue) or into a tube containing PBS, 1%BSA (juvenile). Note, the gating used for isolation of nuclei from juvenile tissue also allowed collection non-mCherry^+^ cells, and these non-ENS cells were removed from downstream analysis using bioinformatic methods.

### Single nuclei RNA-sequencing

The concentration and viability of the single nuclei suspension was measured using acridine orange/propidium iodide or trypan blue using the Luna-FX7 or Eve Automatic Cell Counter. Approximately 10,000 nuclei were loaded on Chromium Chip and partitioned in nanolitre scale droplets using the Chromium Controller and Chromium Next GEM Single Cell Reagents: CG000315 Chromium Single Cell 3’ Reagent Kits User Guide (v3.1 - Dual Index) or CG00052 10x 3 prime v2.0, Chromium Single Cell 3’ Reagent Kits User Guide (v2 Chemistry). Within each droplet, the cells were lysed and the RNA was reverse transcribed. All the resulting cDNA within a droplet shared the same cell barcode. Illumina compatible libraries were generated from the cDNA using Chromium Next GEM Single Cell library reagents in accordance with the manufacturer’s instructions (10x Genomics, CG000201, Chromium Single Cell 3ʹ Reagent Kits v3 User Guide) (adult) or (10x Genomics, CG000315 Chromium Single Cell 3’ Reagent Kits User Guide (v3.1 Chemistry Dual Index) (juvenile). Final libraries are QC’d using the Agilent TapeStation and sequenced (paired-end) using the HiSeq4000 (sequencing read configuration 26-8-0-98) (adult) or Illumina NovaSeq 6000 (sequencing read configuration: 28-10-10-90) (juvenile). Fastq files of reads are deposited at NCBI GEO database GSEXXXXXX.

### Alignment, quality control and analysis of zebrafish snRNA-seq and scRNA-seq data

#### Adult snRNA-seq analysis

Reads were aligned to the Ensembl Danio rerio genome (GRCz11.95) and assembled into cell feature matrices using the 10x Genomics Cell Ranger 7.0.1 software suite. The genome file was modified to include mCherry (Genbank AY678264) and to correct one known genome annotation error (ENSDARG0000009984 is mis-identified as *ebf3a* and was corrected to *ebf1a*) and this modified genome file was used for all zebrafish RNA-seq analysis and is uploaded in the GEO database deposit. To accommodate pre-processed nuclear RNAs, barcodes, features and matrix files were created using Cell Ranger 6.1.2 with the cell ranger count option ‘include-introns’. The resulting Cellranger output (barcodes, features, matrix) was analysed with Seurat (versions 4 and 5) (Hao et al., 2021; Hao et al., 2023), using R (R Core Team (2023) *R: A Language and Environment for Statistical Computing*. R Foundation for Statistical Computing, Vienna, Austria. (https://www.R-project.org/), version 4.3.1 (Beagle Scouts)). Within the generated Seurat object (“Adult ENS”), cells with >600 features and <10% mitochondrial counts were kept for further analysis. Predicted doublets were identified and removed using the Bioconductor package scDblFinder, (Germain et al., 2021), using computeDoubletDensity to compute doublet scores. Genes detected in fewer than 5 cells were removed from analysis and 18193 genes were retained for analysis. Using the Seurat function NormalizeData, counts were normalised to counts per 10,000 and natural log transformed after addition of a pseudocount of 1. Data were scaled using the Seurat function ScaleData with default parameters. Highly variable genes were detected using Seurat’s FindVariableFeatures and the top 2000 were used as input to PCA. The first twenty principal components were used for dimensionality reduction using the Seurat function RunUMAP. Clustering was performed using the Louvain algorithm (via the Seurat function FindClusters) at a resolution of 1.0. To identify marker genes for each cluster, FindMarkers was run with the parameter only.pos=TRUE with other parameters set to default. The resulting clustering and marker gene analysis was used to classify cell types. To analyse adult ENS glia, a Seurat object was created from Adult ENS cluster 0 cells: “Adult ENS Glia”. Using Seurat, this object was analysed as above, to identify clusters and marker genes.

#### Juvenile snRNA-seq analysis

Juvenile snRNA-seq data was aligned, quality controlled and analysed as described for adult snRNA-seq data. Quality controls retained 20923 genes for further analysis, and a Seurat object “Juvenile” was created. The resulting clustering and marker gene analysis identified numerous cell clusters corresponding to non-ENS populations, indicating that Cherry^-^ cells had also been captured during the cell sorting; these clusters expressed non-ENS marker genes (including *vil1*/*epcam*, *myll*/*tpm2*, *fli1*, *wt1*, *tnfb*/*cd74b* - reflecting their identity as intestinal epithelial cells, smooth muscle cells, endothelial cells, mesothelial cells or immune cells) and lacked markers of the ENS (i.e. *elavl3*/*4*, *nos1*, *chata*, *tph1b*, *scn4ab*, *her4.*). Cells from juvenile ENS clusters were used to make a new object (“Juvenile ENS”) were selected and processed using the selection and quality control steps outlined above. From this second juvenile analysis, 19418 genes were retained for further analysis as outlined above.

#### Re-analysis of published larval zebrafish neural crest cell scRNA-seq datasets

Previously published scRNA-seq datasets describing the larval neural crest lineages were obtained from GEO: data from 2dpf and 3dpf larval EGFP^+^ neural crest cells (NCCs) from the *Tg(−4.9sox10:egfp)^ba2Tg^* transgenic line (Howard et al. 2021) (GSE152906, samples GSM4629198 and GSM4629199, respectively) and data from 5dpf NCCs and all derivatives (Cherry^+^ cells from the compound *Tg(−28.5Sox10:Cre)^zf384^;Tg(−3.5ubi:loxP-eGFP-loxP-mCherry)^cz1701^* transgenic (Saunders et al. 2019) (GSE131136, sample GSM376457). Accessed data was analysed according to our standard workflow used for adult dataset as outlined above, except using Cellranger 7.0.1 to produce features, barcodes and matrices. From these, four initial Seurat objects were created: one for each dataset (“2dpf NCCs”, “3dpf NCCs” and “5dpf NCCs”) as well as a dataset merged in Seurat from the 2dpf and 3dpf objects (“2dpf/3dpf NCCs”), using our standard workflow, as outlined for the adult dataset. Because the original datasets included abundant neural crest cells from non-ENS lineages, we used the resulting clustering and marker gene analysis to classify cell types for the selection of ENS cells. Clusters were selected that were enriched for sympatho-enteric neuronal markers (Howard et al., 2021), including *elavl3*, *sox10*, *hand2*, *phox2a*, and *phox2bb* (Suppl. Fig. 4C-I). We subsequently excluded neuronal clusters expressing genes characteristic of spinal neurons (i.e. the posterior homeobox transcription factors *hoxa9*, *hoxa9b*, *hoxc10a*) (Suppl. Fig. 6I) and clusters expressing genes characteristic of Schwann cells (i.e. *mpba*, *mpbb*, *pou3f1* – genes absent from the adult ENS snRNA-seq data) (Suppl. Fig4J, Suppl. Table 1). Based on these selection criteria, the “2dpf/3dpf NCCs” object was subset to clusters 3 and 9 and the “5dpf NCCs” object was subset to clusters 1, 3, 5, 7 and 11. The 2dpf and 3dpf object and the 5dpf object were then integrated in Seurat using FindIntegrationAnchors and IntegrateData with default parameters to create a new Seurat object containing cells from 2, 3, and 5dpf larval ENS lineages (“Larval ENS”) (Figure 7A, Suppl. Fig. 5A-B). The resulting object has positive expression for 18681 genes and was analysed in Seurat as described above for the adult data.

#### Integration of adult, juvenile and larval ENS datasets

Integration of Seurat objects was performed in Seurat for “Adult ENS” and “Juvenile ENS” or for “Adult ENS”, “Juvenile ENS” and “Larval ENS” using FindIntegrationAnchors and IntegrateData with default parameters to create two new Seurat objects: “Adult and Juvenile ENS” and “Combined ENS”. Data was analysed in Seurat as described above for the adult dataset.

#### Cell cycle analysis

A list of genes to be used for zebrafish cell scoring was generated by identifying the zebrafish orthologs of the human genes in the cell scoring gene list (cc.genes data of the Seurat package), using www.orthodb.org and www.zfin.org to identify orthologues (see Suppl. Table 9). The Seurat function CellCycleScoring was used to produce per-cell estimates of S.Score, G2M.Score and Phase.

#### Gene Module and Pseudotime Analysis

To explore relationships between cell populations and infer lineage and pseudotime, “Adult ENS Glia” and “Combined ENS” were analysed using Antler version 0.9.0 (Delile et al. 2019). After extracting counts and ‘phenotype’ information (i.e. age), data were normalised using the Antler normalise function and dispersed genes were selected with select_dispersed_genes with parameters zscore_threshold=-0.5 and data_status=“Normalised”. Gene modules were identified with gene_modules$identity with parameters corr_t=0.3, corr_min=3, mod_min_cell=10 and mod_consistency_thresh=0. Cell clusters were identified using cell_clusters$identify. A summary heatmap was produced using the Antler function plot_transcriptome_summary.

Slingshot version 2.8.0 (Street et al., 2018) was used on “Larval ENS” and “Combined ENS”. First analysis indicated that the “Combined ENS” cluster 11 (which expresses multiple smooth muscle markers, *myh11a*, *acta1a*, *tagln*, *tpm2* (Suppl. Table 5) as well as expressing ENS markers such as *elavl3* and *scn4ab* (Suppl. Figure 8G, H)) was appearing as an intermediate cluster in all lineages, which we interpret as artificial and reflecting a potential doublet population. We therefore created a new Seurat object to exclude cluster 11, “Combined ENS_2”, to be used for further analysis. For “Larval ENS” and “Combined ENS_2”, start clusters 1 and 4 were designated, respectively, and end clusters were not pre-specified; other parameters used default values.

### Multi-species scRNA-seq and snRNA-seq dataset analysis

#### Re-analysis of published mouse and human ENS scRNA-seq and snRNA-seq datasets

Single cell 10x raw count data from the small intestine of P21 Baf53b-cre mice (Morarach et al. 2021) was obtained from GEO under accession GSE149524 and was filtered for >1500 and <8000 features, <60000 counts and <10% mitochondrial counts. Neuronal cluster annotations reported in (Morarach et al. 2021), were obtained from the authors. Single nuclei 10x raw count data from the colon, ileum and duodenum of adult Phox2b-CFP mice was obtained from GEO under accession GSE153202 and was filtered for >1000 and <8000 features (May-Zhang et al. 2021). Of note, no original cluster annotations were available for this dataset. RAISIN MIRACL-seq 10x raw count data and metadata for glia and neurons from the mouse small intestine and colon, and the human colon (Drokhlyansky et al. 2020), were obtained from https://singlecell.broadinstitute.org/single_cell under accession SCP1038. Adult zebrafish raw count data was obtained and filtered as described in the section ‘Adult snRNA-seq analysis’. All quality control filters used for public datasets were based on those reported in the original associated publications.

#### Integration of mouse, human and zebrafish ENS datasets

To facilitate cross-species analysis, we produced a metagene table based on gene orthologies ORTHOLOGY-ALLIANCE_COMBINED.tsv available at https://www.alliancegenome.org/downloads. For human/mouse/fish metagenes we formed a tri-partite graph whose vertices are the genes of each of the three genomes. Each orthology is encoded as an edge in this graph. We then used igraph version 1.6.0 (Csardi et al., 2024) to compute the connected components of this graph. We retained those connected components which contained at least one gene from each species. The resulting meta-genes are listed in Suppl. Table 10. For each cell in the combined data set we took the expression level of each meta-gene to be the sum of the expressions of each of the genes of that species in that meta-gene. Mouse protein coding genes were obtained from Ensembl using the R biomaRt 2.56.1 package and, after filtering out mitochondrial genes, were converted to corresponding metagenes. These metagenes were selected for downstream analysis. This integrated dataset is referred to as “Integrated Species ENS”.

The resulting raw count protein coding metagene data was analysed using the Seurat 4.9.9.9059 software (Hao et al. 2024). It was observed that the RAISIN MIRACL-seq glial data contained a number of cells that did not express canonical glial markers (e.g. SOX10-Sox10-sox10, S100B-S100b-s100b, PLP1-Plp1-plp1a, GFAP-Gfap-gfap). To remove contaminating populations from the data we selected only cells with non-zero expression of at least one of the glial markers SOX10-Sox10-sox10, S100B-S100b-s100b, PLP1-Plp1-plp1a or GFAP-Gfap-gfap. Additionally, cells with non-zero counts of the neuronal markers ELAVL4-Elavl4-elavl4, NOS1-Nos1-nos1, CHAT-Chat-chata were removed from the glial data.

Each dataset was normalised using the Seurat SCTransform function. Data was integrated using Harmony 1.2.0 (Korsunsky et al. 2019) accessed through the Seurat interface, setting the normalisation.method parameter to “SCT”. 30 dimensions from the resulting Harmony embeddings were selected for downstream dimensionality reduction (UMAP) and clustering using the Louvain algorithm. A clustering resolution of 0.1 was selected for further analysis.

Prior to marker identification, raw counts were normalised to counts per 10,000 and log1p transformed. Cluster markers (for the resolution 0.1 clusters identified using the integrated data) were identified separately for each species using a Wilcoxon test as implemented by the Seurat FindAllMarkers function. This facilitated the identification of markers common to all three species.

A graph-based representation of relationships between cluster annotations from different datasets was constructed in R. Centroids were calculated for each set of annotated cells in the harmony batch-corrected reduced dimensions. The package cccd was used to construct a nearest neighbour graph between centroids using the function nng(), with the number of nearest neighbours *n* set to 2. The igraph package (Csárdi and Nepusz 2006) was used to plot the resulting graph, applying the force-directed layout algorithm by Fruchterman and Reingold (Fruchterman and Reingold 1991). Pairwise correlations between metagene expression profiles were calculated using the cor() function in R and visualised using the corplot package (Wei 2024). Functional analysis was performed on genes shared by glial cells from the mouse, human and zebrafish datasets using the g:Profiler accessed programmatically using the gprofiler2 R package (Kolberg et al. 2023; Kolberg et al. 2020).

### Counting and statistics

For quantifications of cells in adult gut tissue, nine random regions of the gut were analysed, three from each of the main gut regions (foregut, midgut and hindgut). A minimum of 1000 HuC/D^+^ ENS neurons were analysed. Cell counting was performed directly on Z-stacks using the Cell Counter plugin in Fiji. Data plots were produced using GraphPad Prism 10. Count values expressed as mean ± standard deviation (SD).

## Acknowledgements

We are grateful to Herwig Baier and Tatjana Sauka-Spengler for use of the *TgBAC(chata:GAL40VP16^mpn20^; UAS:Dendra-kras)* and *Gt*(*foxd3-mcherry*)*^ct110aR^* lines, respectively. We wish to thank the Francis Crick Institute’s Aquatics Biological Research Facility, Flow Cytometry and Genomics Science Technology Platforms for their important contributions to this work and members of the Pachnis lab for their valuable insights and discussions. This work was funded by the Francis Crick Institute, which receives core funding from Cancer Research UK (CC2117), the UK Medical Research Council (CC2117) and the Wellcome Trust (CC2117). A.L. was supported by an Early Career Award from the Wellcome Trust (225712/Z/22/Z).

---

Suppl. Table 1 Unbiased analysis of top differentially expressed genes in adult zebrafish ENS Seurat clusters. Relates to Suppl. Fig. 2A.

Suppl. Table 2 Unbiased analysis of top differentially expressed transcription factors in adult zebrafish ENS neuron Seurat clusters (clusters 1-9), depicted in Suppl. Fig. 2I.

Suppl. Table 3 Unbiased analysis of top differentially expressed genes in adult zebrafish ENS glia Seurat clusters. Relates to Fig. 3B.

Suppl. Table 4 Unbiased analysis of top differentially expressed genes in the larval zebrafish ENS dataset Seurat clusters. Relates to Suppl. Fig. 7A.

Suppl. Table 5 Unbiased analysis of top differentially expressed genes in the combined larval, juvenile and adult zebrafish ENS dataset Seurat clusters. Relates to Suppl. Fig. 10A.

Suppl. Table 6 Number of cells per cluster in the integrated zebrafish, mouse, human dataset that derive from each dataset. Relates to Suppl. Fig. 12A, B.

Suppl. Table 7 Cluster marker genes shared across all three species (human, mouse, zebrafish). Metagenes indicated. Note metagene names do not list all orthologs assigned to the metagene (see Suppl. Table 10 for complete list). Relates to Fig. 6A, L.

Suppl. Table 8 The distribution of zebrafish cells, distinguished according to their original Seurat cluster, within the Seurat clusters of the integrated zebrafish, mouse, human dataset. Relates to Fig. 6C.

Suppl. Table 9 List of zebrafish genes to be used for cell cycle scoring (see methods for details). Relates to Suppl. Fig. 5B, C.

Suppl. Table 10 Metagenes used for cross-species analysis (see methods for details). Relates to Fig. 6, Suppl. Fig. 12.

**Suppl. Fig. 1.**
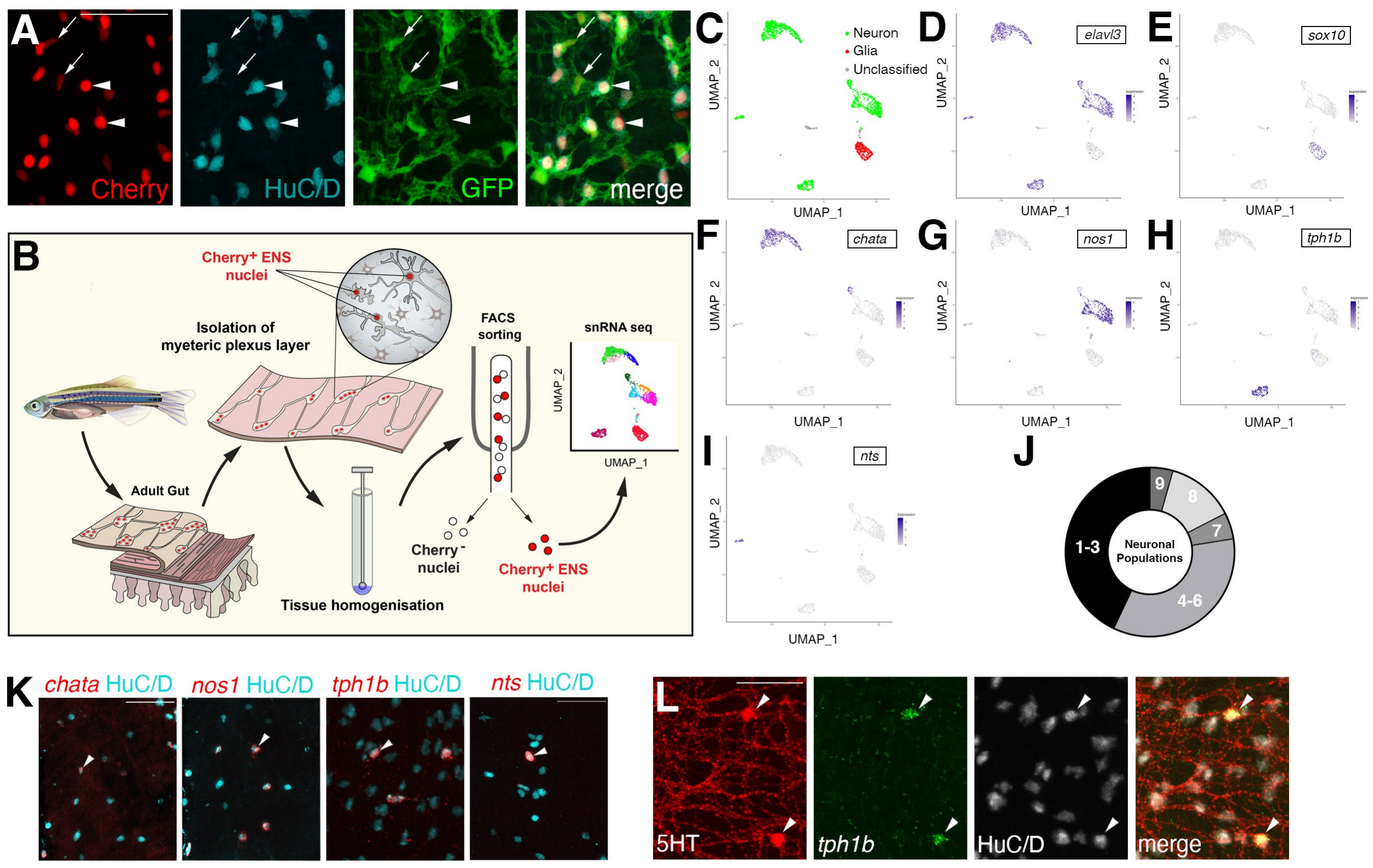
snRNA-seq of the adult zebrafish ENS identifies neuronal subpopulations and glia. **(A)** Adult myenteric preparation from *Tg(−4725sox10:Cre;βactin-LoxP-STOP-LoxP-hmgb1-mCherry*;*her4.3:EGFP)* transgenic fish (referred to hereafter as *Tg(sox10:Cre;Cherry*;*her4.3:EGFP)*) immunostained for Cherry to identify neural crest derivatives in the gut (Cherry^+^, red), which includes HuC/D^+^ neurons (blue, arrowhead) and GFP^+^ glia (green, arrows). **(B)** Schematic depicting the method used for isolating ENS nuclei for snRNA-seq experiments, including myenteric preparation from adult *Tg(sox10:Cre;Cherry)* zebrafish, nuclei isolation and FACS sorting of Cherry^+^ nuclei. **(C)** UMAP coloured by cell type (glia or neuron) based on expression of *elavl3* and *sox10*, with clusters 1-9 identified as neuronal and cluster 0 as glial with clusters 10-12 unassigned to either group (Unclassified). **(C-I)** Log normalised gene expression in individual cells depicted on the adult snRNA-seq UMAP (from Figure 1 A) for: *elavl3* **(D)**, *sox10* **(E)**, *chata* **(F)**, *nos1* **(G)**, *tph1b* **(H)** and *nts* **(I)**. **(J)** Pie chart showing the total neuron population in the adult zebrafish ENS scRNA-seq dataset (1525 cells) that correspond to cholinergic neurons (clusters 1-3, 655 cells), nitrergic neurons (clusters 4-6, 527 cells), *chata*^+^*alk*^+^ neurons (cluster 7, 77 cells), serotonergic neurons (cluster 8, 199 cells) and neurotensinergic (cluster 9, 67 cells). **(K)** Adult zebrafish gut myenteric preparations validating the expression of *chata*, *nos1*, *tph1b* and *nts* (red) within HuC/D^+^ ENS neurons (cyan), with arrowheads indicating overlap in representative cells **(L)** Neurons immunoreactive for the serotonergic marker 5-HT (red, arrowheads) also express *tph1b* (green). Confocal images in A, K and L are max projections of short confocal stacks, with 50µm scale bars shown in first panels.

**Suppl. Fig. 2.**
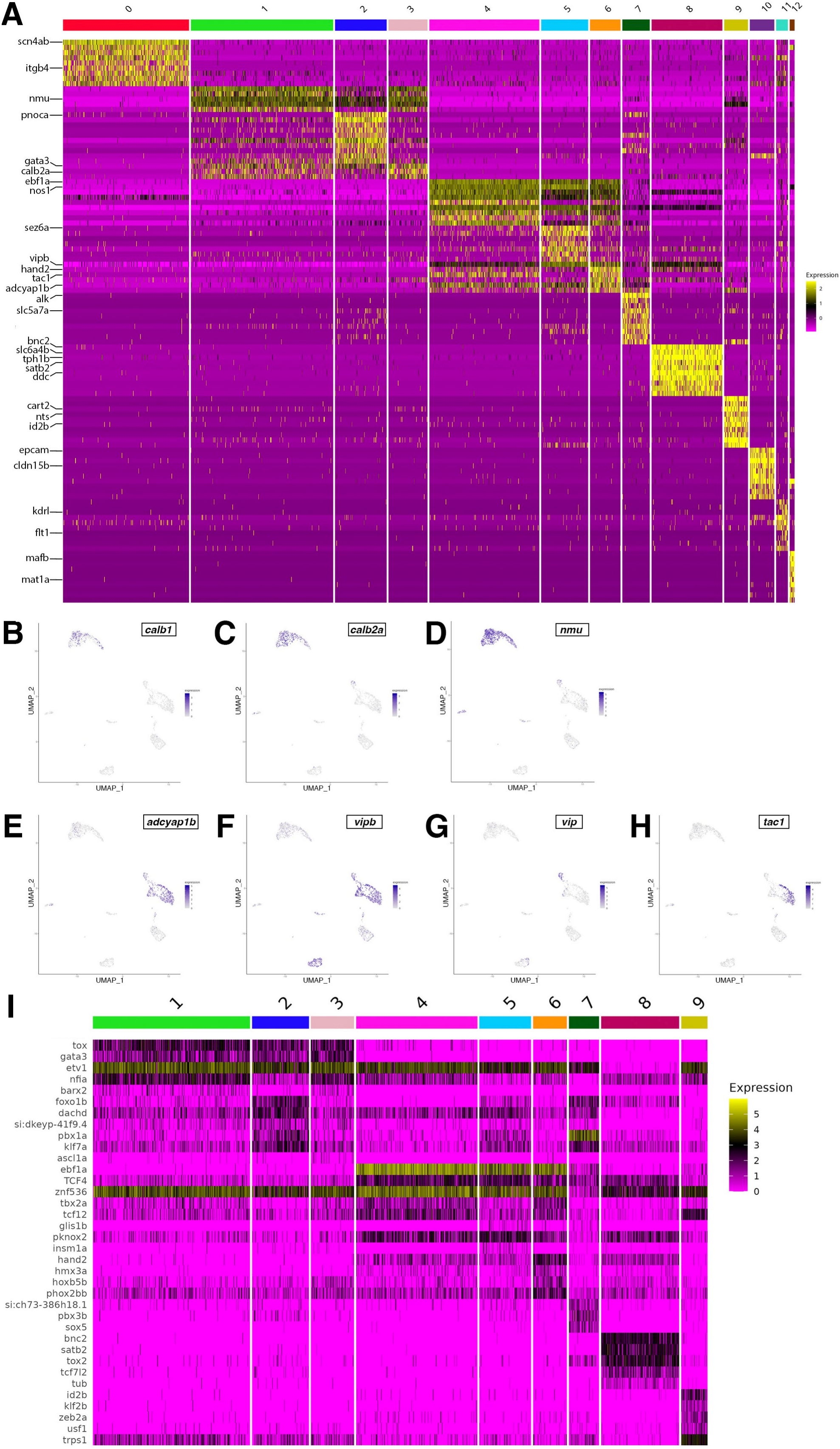
Neuronal subpopulations in the adult zebrafish ENS delineated by genes encoding neuropeptides, neurotransmitter synthesis proteins and transcription factors. **(A)** Heat map of scaled, log-normalised gene expression (colour bar) for the top 5 most significant cluster-defining genes for each cluster, with select genes indicated (full list in Suppl. Table 1). Proportion of the 1995 cells in each cluster indicated by the colour bar, with numbers of cells per cluster as follows: 0 = 354, 1 = 400, 2 = 145, 3 = 110, 4 = 309, 5 = 132, 6 = 86, 7 = 77, 8 = 199, 9 = 67, 10 = 69, 11 = 33, 12 = 14. **(B-H)** Log normalised gene expression in individual cells depicted on the adult snRNA-seq UMAP (from Figure 1 A) for: *calb1* **(B)**, *calb2a* **(C)**, *nmu* **(D)**, *adcyap1b* **(E)**, *vipb* **(F)**, *vip* **(G)** and *tac1* **(H)**. **(I)** Heat map of scaled, log-normalised gene expression (colour bar) for the top 10 significant cluster-defining transcription factors for the 9 neuronal clusters (see Suppl. Table 2).

**Suppl. Fig. 3.**
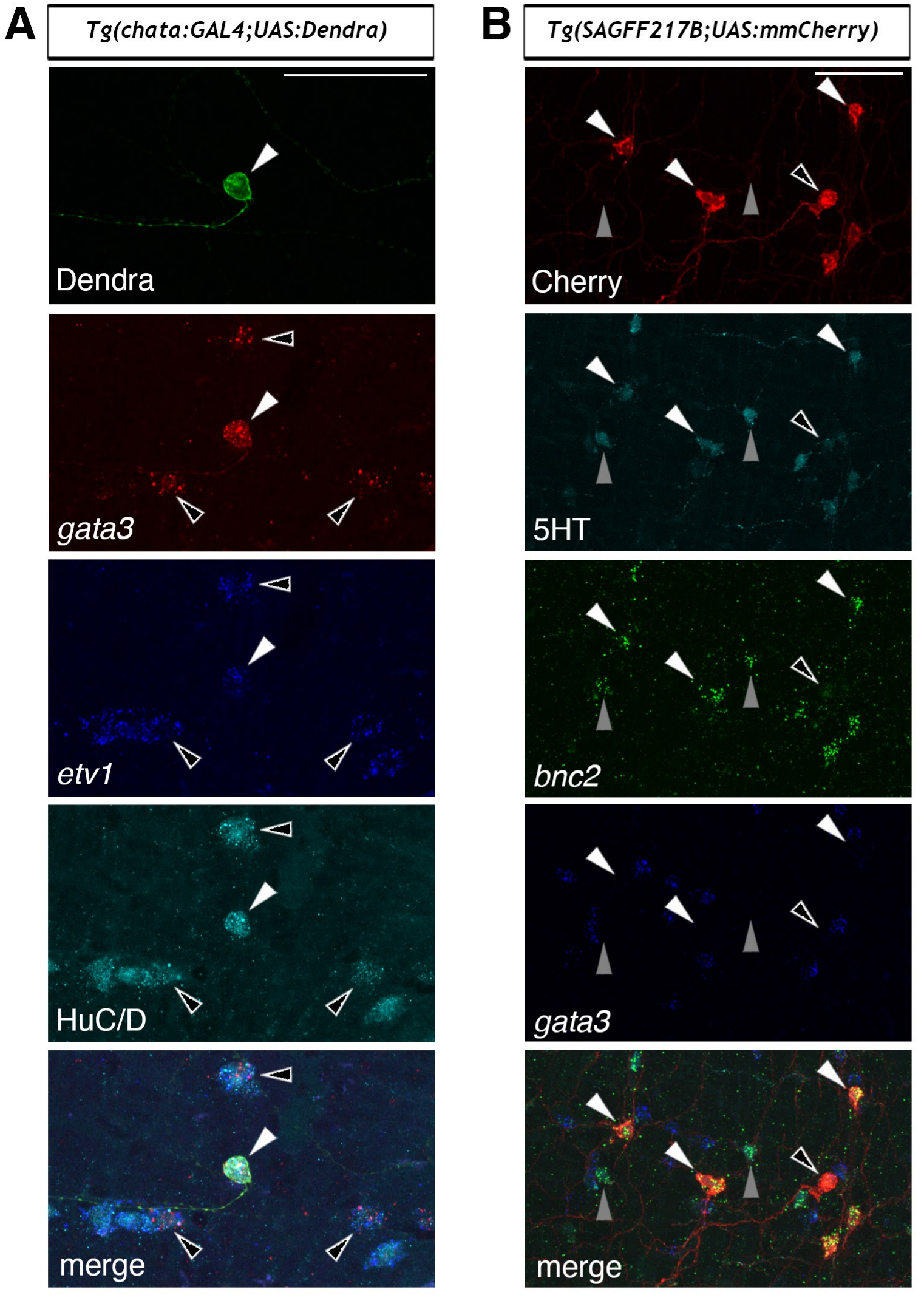
Transgenic zebrafish lines that can be used to identify neuronal cell populations. **(A)** Adult gut myenteric preparations from *TgBAC(chata:GAL40VP16^mpn20^; UAS:Dendra-kras)* transgenic line showing Dendra immunoreactivity (green, white arrowhead) in a subpopulation of cholinergic neurons (defined by expression of *gata3* (red), *etv1* (blue) and HuC/D (cyan)), including the neuronal process of labelled cells. However, not all gata3^+^etv1^+^HuC/D^+^ are labelled by this transgenic (outline arrowhead). **(B)** Adult gut myenteric preparation from *Tg(SAGFF217B;UAS:mmCherry)* zebrafish revealing Cherry immunoreactivity (red) is found in a subpopulation of 5-HT immunoreactive (cyan) and *bnc2* expressing (green) serotonergic neurons (white arrowheads), whereas other 5-HT^+^*bnc2*^+^HuC/D^+^ cells are not Cherry^+^ (grey arrowheads). Cherry expression is also detected in cells that are 5-HT^-^*bnc2*^-^*gata3*^-^ (outline arrowhead). Notably, Cherry is also found in neuronal processes of expressing cells. All confocal images are max projections of short confocal stacks. 50µm scale bar shown in the first panels of A-B.

**Suppl. Fig. 4.**
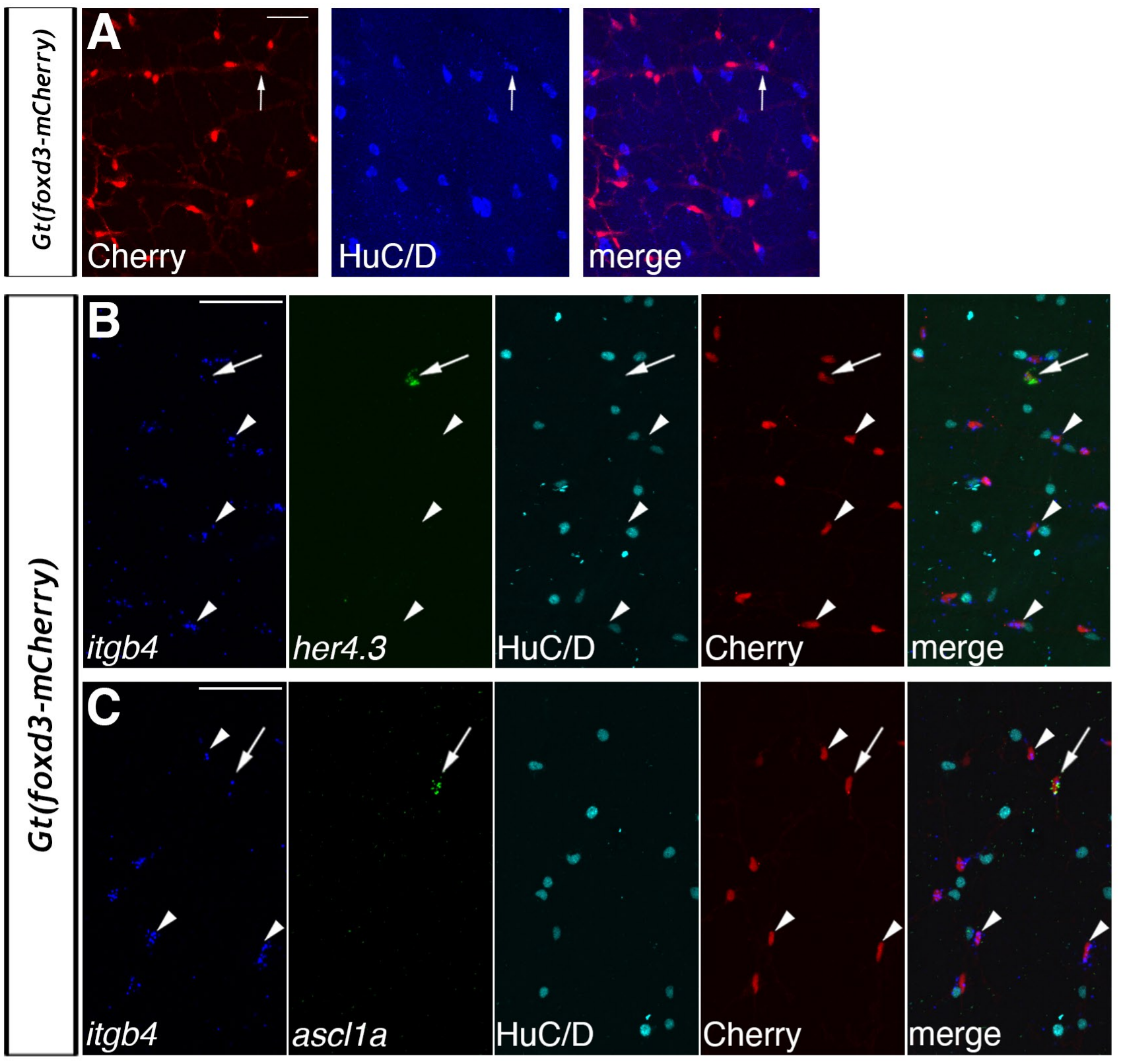
Expression of *itgb4* is examined in adult *Gt(foxd3-Cherry)* zebrafish myenteric preparations. **(A)** The *Gt(foxd3-Cherry)* transgenic labels the non-neuronal compartment of the adult ENS; expression of Cherry (red) is essentially mutually exclusive with expression of HuC/D (blue). Rare cells that express Cherry at low levels (Cherry^low^) also express HuC/D (arrow). **(B)** In addition to HuC/D^-^Cherry^+^ cells (arrowheads), *itgb4* is also expressed in *her4.3*-expressing cells (green) that are HuC/D^-^Cherry^+^ (arrow). All confocal images are max projections of short confocal stacks. **(C)** Expression of *itgb4* (blue) is seen in HuC/D^-^Cherry^+^ cells (arrowheads) as well as *ascl1a*-expressing cells (green) that are HuC/D^-^Cherry^+^ (arrow). 50µm scale bar shown in the first panels of A-C.

**Suppl. Fig. 5.**
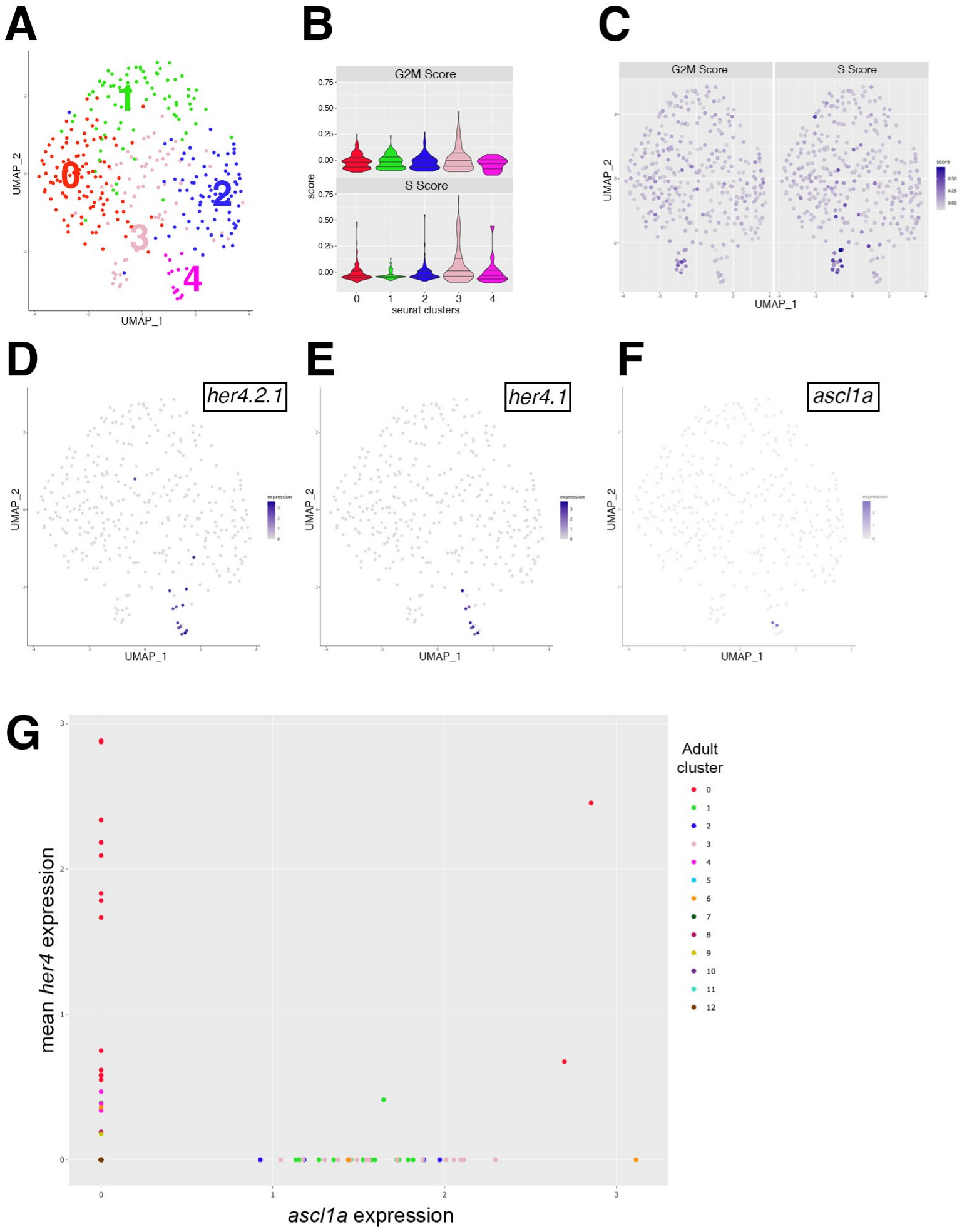
Subsets of adult ENS glia express proliferation and neurogenic genes. **(A)** UMAP of glial snRNA-seq data (adult glia cluster 0, Figure 1) coloured by glial subcluster. **(B)** Violin plot reflecting the cell cycle score of each glia subcluster as either G2M or S, with the small cluster 3 having the highest cell cycle scores. **(C)** Mean expression of genes used for cell cycle score overlaid on the adult glia subclustering UMAP. **(D-F)** Log normalised gene expression of *her4.2.1* (D), *her4.1* (E) and *ascl1a* (F) in individual cells depicted on the adult glia subclustering UMAP. **(G)** Scatter plot showing the relationship between the expression of ascl1a (x-axis) and the mean expression of *her4* paralog genes (*her4.1*, *her4.2*, *her4.2.1*, *her4.4*) (y-axis) within the full adult ENS snRNA-seq dataset, with individual cells identified according to their UMAP cluster (see Fig. 1A). Cells that express exclusively *her4* genes (found on y-axis) are from the glia cell cluster (cluster 0, red), whereas cells that express exclusively *ascl1a* (found on x-axis) are associated with various neuronal cell clusters (clusters 1, 2, 3, and 6). A small number of cells co-express *her4* genes and *ascl1a* and are variously from glial and neuronal cell clusters. Note that all cells which express neither of these genes show up as a single dot at (0,0) whose cluster colour should not be taken as representative.

**Suppl. Fig. 6.**
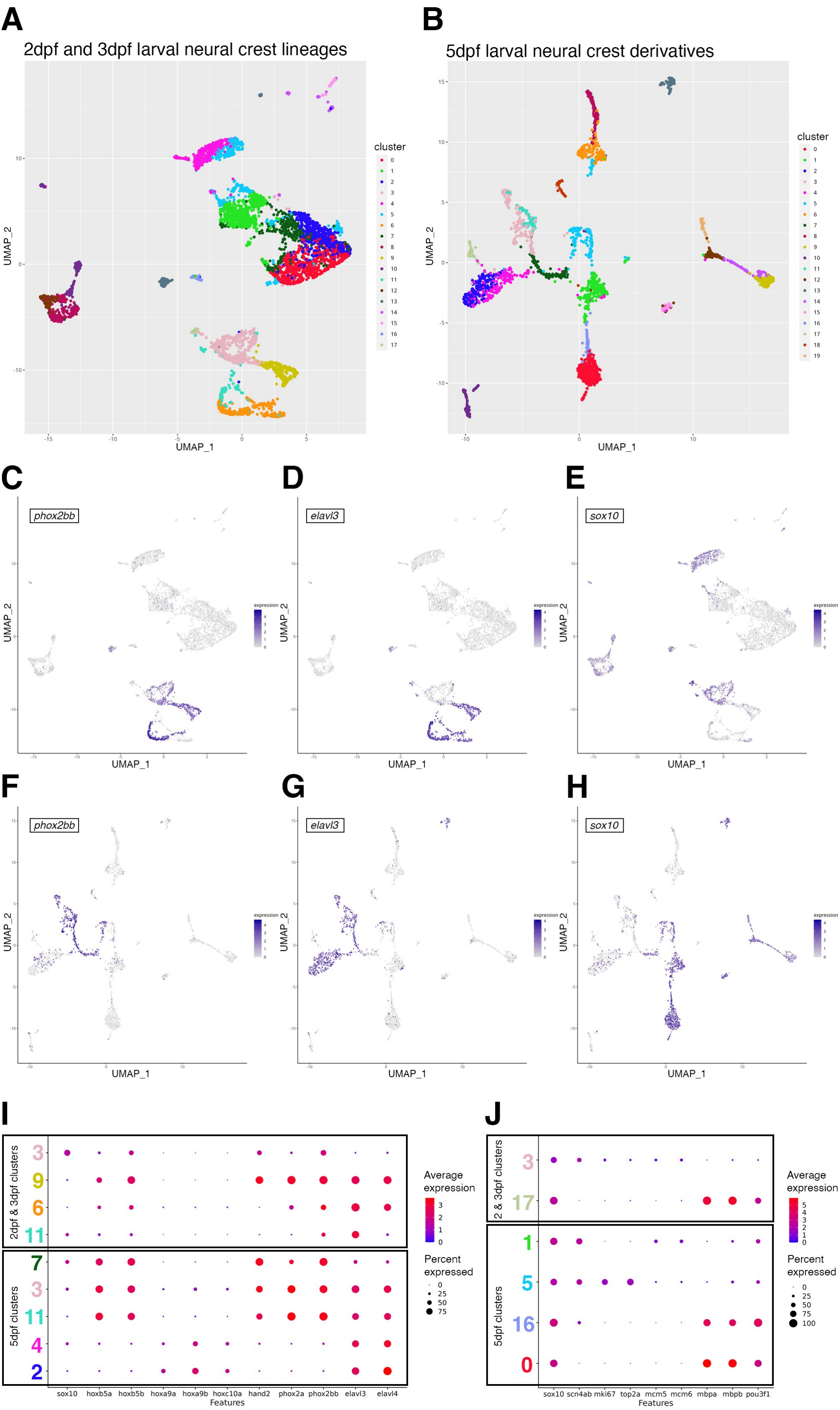
Reanalysis of two published larval neural crest scRNA-seq datasets and the selection of ENS progenitors and neuronal derivatives for combination in further analysis. **(A-B)** Previously published larval zebrafish scRNA-seq datasets have been reanalysed using our standard workflow and UMAP representation of sequenced cells with clusters arising from unsupervised clustering shown: **(A**) data from 2dpf and 3dpf from neural crest cells and their recent derivatives (EGFP^+^ cells from the *Tg(−4.9sox10:egfp)^ba2Tg^* transgenic line (Howard et al. 2021) and **(B)** data from 5dpf neural crest cells and all derivatives (Cherry^+^ cells from the compound *Tg(−28.5Sox10:Cre)^zf384^;Tg(−3.5ubi:loxP-eGFP-loxP-mCherry)^cz1701^* transgenic (Saunders et al. 2019). **(C-E)** Log normalised gene expression of *phox2bb* (C), *elavl3* (D) and *sox10* (E) overlaid on the UMAP of 2dpf and 3dpf larval neural crest cell lineages (A) identifies clusters 3, 6, 9, 11 and 17 as neural. **(F-H)** Log normalised gene expression of *phox2bb* **(F)**, *elavl3* **(G)** and *sox10* **(H)** overlaid on the UMAP of 5dpf larval neural crest derivatives (B) identifies clusters 0-5, 7, 11, and 16 as neural. **(I-J)** Dot plot showing the gene expression profiles used to identify those neural cells corresponding to ENS neural lineages for further analysis. The colour scale represents the mean expression level; dot size represents the percentage of cells with non-zero expression within a given cluster**. (I)** On the basis of expressing either *sox10* or *elavl3/4*, along with sympatho-enteric neuronal markers, including *sox10*, *hand2*, *phox2a*, and *phox2bb* (Howard et al. 2021), and the anterior hox genes *hoxb5a/b*, clusters 3 and 9 were selected from the 2dpf & 3dpf data, and clusters 7, 3, and 11 were selected from the 5dpf data. From the 5dpf data, clusters 4 and 2 were excluded on the basis of posterior hox gene expression, including *hoxa9a*, *hoxa9b* and *hoxc10a*. **(J)** Although *sox10* is expressed, 2dpf & 3dpf cluster 17 and 5dpf data clusters 0 and 16 were excluded from subsequent analysis on the basis of expression of genes characteristic of Schwann cells (*mbpa/b* and *pou3f1*) that are moreover absent from the adult ENS snRNA-seq data (Suppl. Table 1).

**Suppl. Fig. 7.**
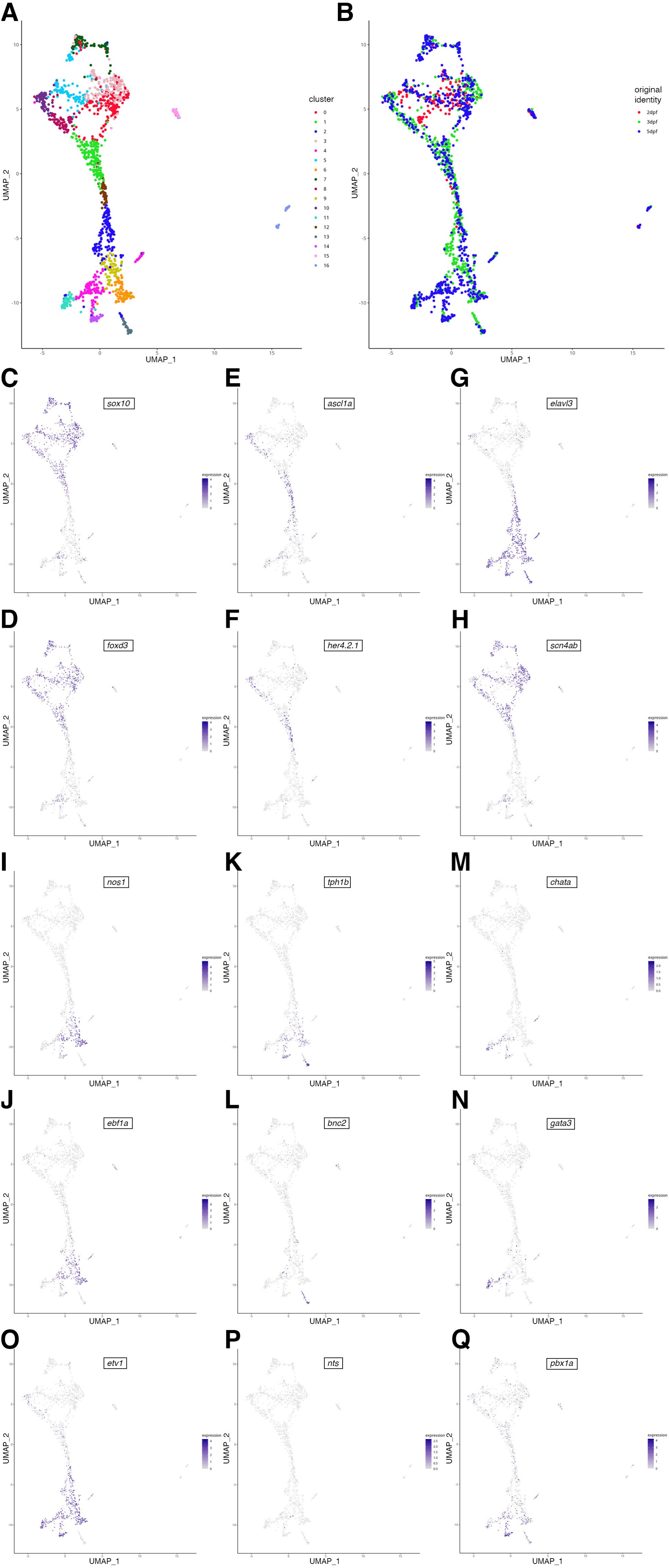
Analysis of combined larval datasets identifies progenitor, neurogenic and neuronal populations expressing the same genes characterising the adult ENS. Selected larval clusters (clusters 3 and 9 from the 2dpf and 3dpf data and clusters 1, 3, 5, 7, and 11 from the 5dpf data. See Suppl. Fig. 6 for details) were integrated to create a dataset of neural cells from 2, 3, and 5dpf larval neural crest lineages that is enriched for ENS cells. **(A)** UMAP representation of combined larval datasets with the 17 subclusters delineated by unsupervised clustering depicted. **(B)** UMAP representation of combined larval datasets overlayed by the dataset origin (either 2dpf, 3dpf or 5dpf). **(C-Q)** scRNA-seq data shown as log normalised gene expression in individual cells overlayed on the larval UMAP representation for: *sox10* **(C)**, *foxd3* **(D)**, *scn4ab* **(E)**, *elavl3* **(F)**, *ascl1a* **(G)**, *her4.2.1* **(H)**, *chata* **(I)**, *nos1* **(J)**, *alk* **(K)**, *tph1b* **(L)**, *nts* **(M**), *etv1* **(N)**, *gata3* **(O)**, *ebf1a* **(P)**, *pbx1a* **(Q),** *bnc2* **(R)**, *id2b* **(S)**.

**Suppl. Fig. 8.**
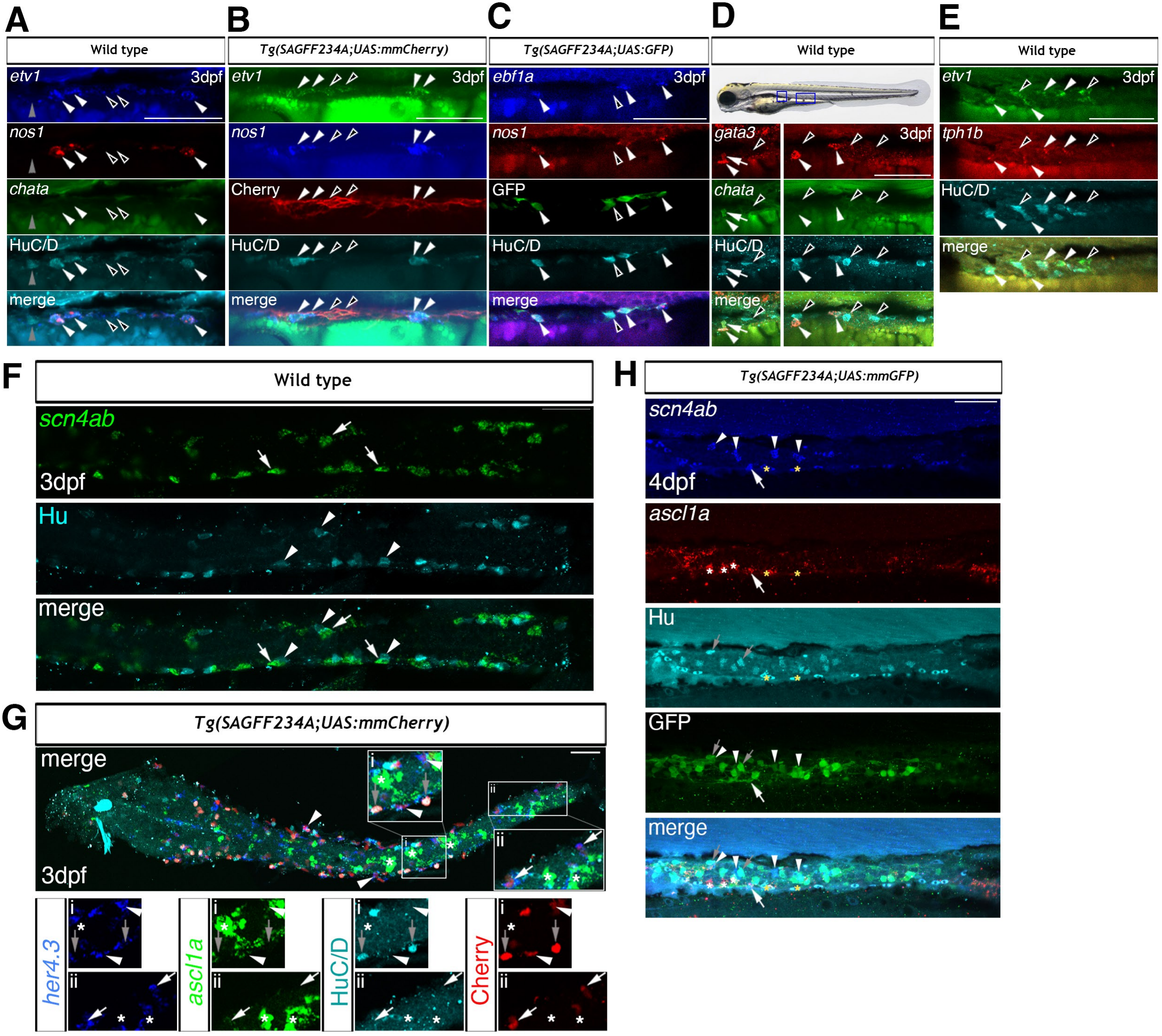
Expression analysis of select genes in zebrafish larvae reveals their developmental expression dynamics. **(A-E)** Expression of select transcription factors in the developing larval ENS at 3dpf. Representative cells indicated. **(A)** At 3dpf, expression of *etv1* (blue) is observed in HuC/D^+^ neurons (cyan) that express *nos1* (red), but not *chata* (green) (white arrowheads), while some *etv1*-expressing cells are HuC/D^-^*nos1*^-^*chata^-^* (outline arrowheads). HuC/D^+^ neurons that do not express *etv1*, *nos1* or *chata* are also observed (grey arrowhead). **(B)** At 3dpf, the neural crest-derived ENS can be visualised using the *Tg(SAGFF234A;UAS:mmCherry)* transgenic (red). At this stage *etv1* expression (green) is observed in some *nos1*-expressing (blue), HuC/D-expressing (cyan) neurons (white arrowheads), but also in Cherry^+^ ENS cells that express neither *nos1* nor HuC/D (outline arrowheads). **(C)** At 3dpf, the ENS is visualised using the *Tg(SAGFF234A;UAS:GFP)* transgenic (green). Expression of *ebf1a* (blue) is observed in *nos1*-expressing (red), HuC/D-expressing (cyan) neurons (white arrowheads). Other HuC/D^+^ ENS cells are *ebf1a*^-^*nos1^-^* (outline arrowhead). **(D)** At 3dpf, *gata3* expression (red) is observed in *chata*-expressing (green) and HuC/D-expressing (cyan) neurons (white arrow), and *gata3*^+^*chata*^-^ HuC/D^+^ cells are also observed (white arrowheads). Other HuC/D^+^ neurons do not express either *gata3* or *chata* (outline arrowheads). **(E)** At 3dpf, *tph1b* expression (red) is observed in HuC/D^+^ neurons (cyan) that express *etv1* (green) (white arrowheads). Other *etv1* expressing cells do not express *tph1b* (outline arrowheads). **(F-H)** Larval ENS progenitors express genes also expressed in adult ENS glia. **(F)** In 3dpf larvae, *scn4ab* is expressed along the gut (cyan, arrowheads) in close association with HuC/D-expressing ENS neurons (blue, arrows). **(G)** Using the *Tg(SAGFF234A;UAS:mmCherry)* transgenic to render the entire ENS linage Cherry^+^ (red), in 3dpf dissected gut tissue we observe that the expression of *her4.3* (blue, arrowheads) overlaps with the expression of *ascl1a* (green) and is excluded from HuC/D^+^ neurons (cyan, grey arrows). Note, *ascl1a* is also expressed in abundant secretory cells of the gut intestinal epithelia (Roach et al. 2013), which are non-ENS cell types (Cherry^-^, asterisks). Regions in boxes i and ii are shown at higher magnification in inset panels. **(H)** In 4dpf larval *Tg(SAGFF234A;UAS:GFP)* transgenics, in which the entire ENS linage is rendered GFP^+^ (green), *scn4ab* (blue, white arrow and arrowheads) is absent from HuC/D^+^ cells (cyan, grey arrows) and is primarily expressed in ENS cells that are *ascl1a ^−^* (arrowheads), but some cells are *scn4ab*^+^*ascl1a*^+^ (red, arrow). Note *ascl1a* expression in non-ENS lineages (white asterisks) correspond to known expression in secretory cells of the gut intestinal epithelia (Roach et al. 2013) and some cells exhibit nonspecific/auto-fluorescence (yellow asterisks). All images are max projections of short confocal stacks. 50µm scale bar shown in first panels.

**Suppl. Fig. 9.**
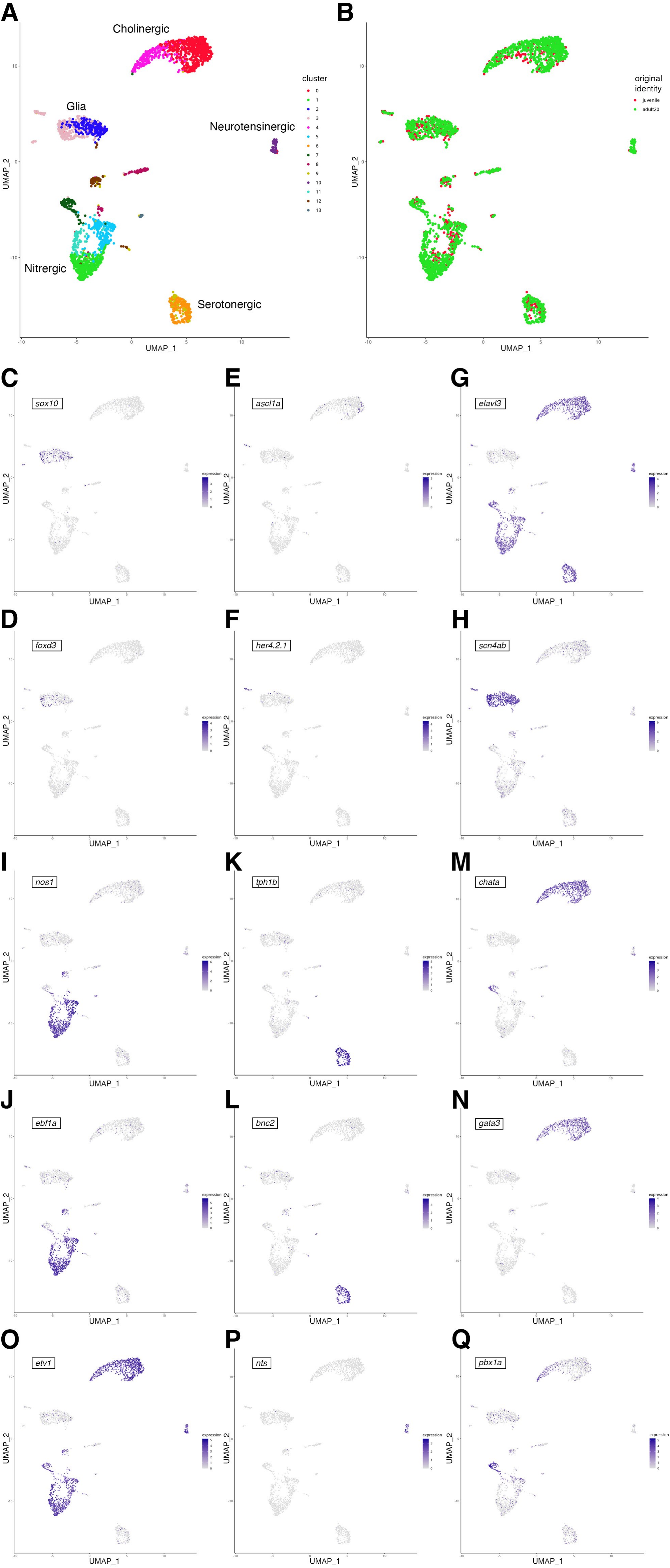
Combined juvenile and adult snRNA-seq datasets show considerable overlap. **(A)** UMAP representation of combined juvenile and adult datasets with the 14 subclusters delineated by unsupervised clustering depicted. **(B)** UMAP representation of combined juvenile and adult datasets coloured by the dataset origin (either juvenile or adult). **(C-Q)** scRNA-seq data shown as log normalised gene expression in individual cells overlayed on the combined juvenile and adult UMAP representation for: *sox10* **(C)**, *foxd3* **(D)**, *scn4ab* **(E)**, *elavl3* **(F)**, *ascl1a* **(G)**, *her4.2.1* **(H)**, *chata* **(I)**, *nos1* **(J)**, *alk* **(K)**, *tph1b* **(L)**, *nts* **(M**), *etv1* **(N)**, *gata3* **(O)**, *ebf1a* **(P)**, *pbx1a* **(Q),** *bnc2* **(R)**, *id2b* **(S)**.

**Suppl. Fig. 10.**
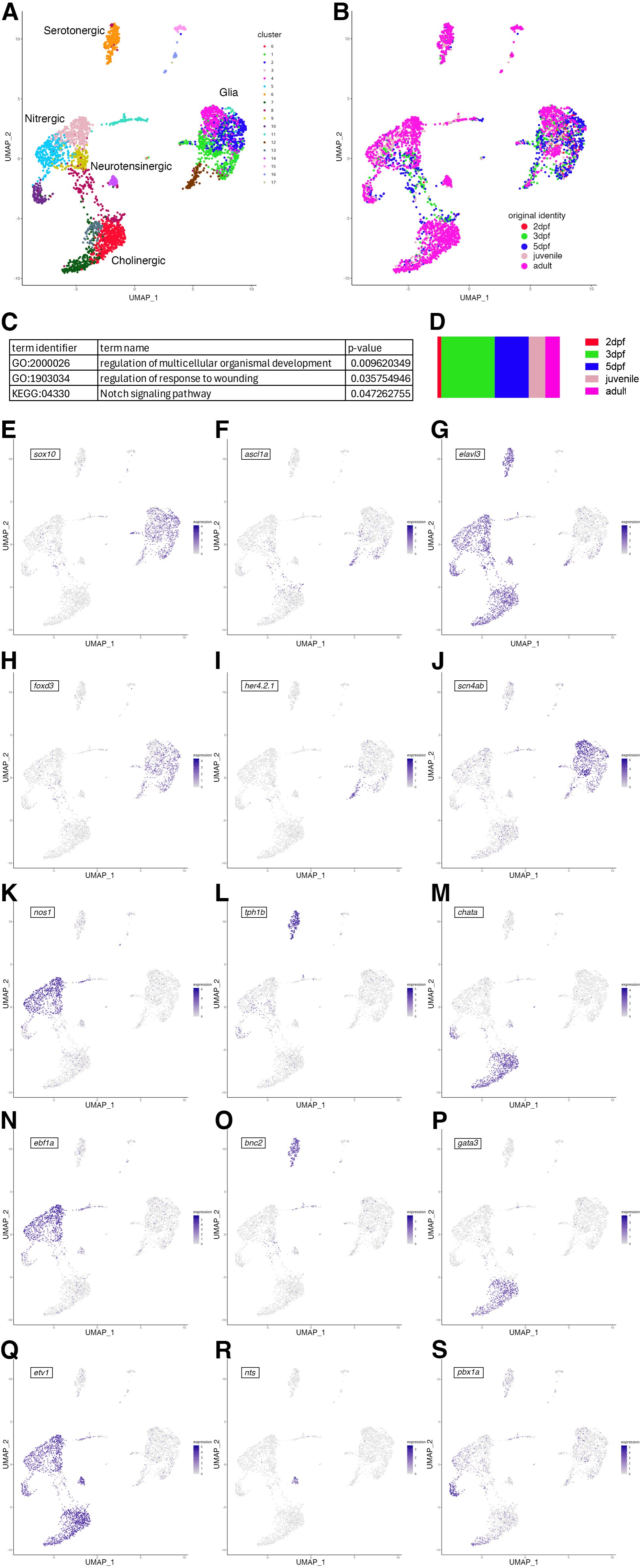
Combined adult, juvenile and larval sc/snRNA-seq datasets show extensive overlap of glia with progenitors and overlap of larval neurons with juvenile/adult neurons. **(A)** UMAP representation of combined adult, juvenile and larval datasets with the 18 subclusters delineated by unsupervised clustering depicted. **(B)** UMAP of combined data overlayed to demonstrate the original dataset identity for individual cells (2dpf, 3dpf, 5dpf, juvenile, or adult). **(C)** Stacked bar plot indicating the original dataset identity of cells contributing to the 4110 cells of the combined dataset: 2dpf (148 cells), 3dpf (539 cells), 5dpf (754 cells), juvenile (674 cells), adult (1995 cells). **(D)** Table showing analysis of gene ontology (GO) terms associated with cluster 12 from the combined data, with the GO or KEGG pathway identifier, name and associated p-value shown. **(E)** Stacked bar plot indicating the original dataset identity of the 126 cells contributing to combined dataset cluster 12 and their relative proportions in the cluster: 2dpf (4 cells), 3dpf (55 cells), 5dpf (35 cells), juvenile (17 cells), adult (15 cells). **(F-S)** scRNA-seq data shown as log normalised gene expression in individual cells overlayed on the combined adult, juvenile and larval UMAP representation for: *sox10* **(F)**, *foxd3* **(G)**, *scn4ab* **(H)**, *elavl3* **(I)**, *ascl1a* **(J)**, *her4.2.1* **(K)**, *chata* **(L)**, *nos1* **(M)**, *alk* **(N)**, *tph1b* **(O)**, *nts* **(P**), *etv1* **(Q)**, *gata3* **(R)**, *ebf1a* **(S)**, *pbx1a* **(T),** *bnc2* **(U)**, *id2b* **(V)**.

**Suppl. Fig. 11.**
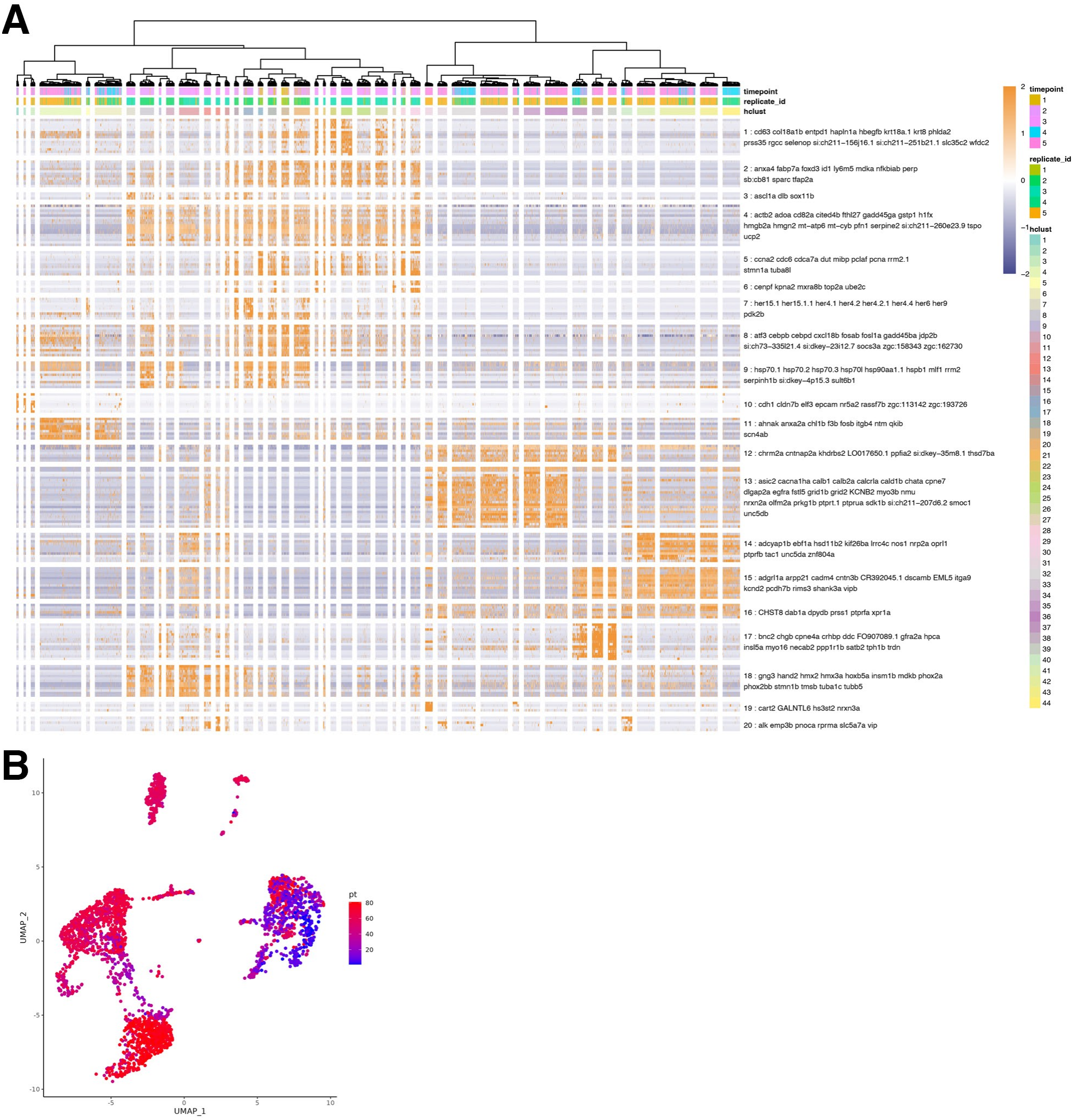
Additional information relating to Figure 5 and the generation of cell trajectories from the combined adult, juvenile and larval sc/snRNA-seq datasets. **(A)** Heatmap (scaled normalised expression) of all gene modules (numbered on the left) identified using the ANTLER algorithm within the combined adult, juvenile and larval sc/snRNA-seq datasets identifies 20 gene modules within the data, whose transcriptional profile is shown in a heat map with timepoints 1,2,3,4 and 5 corresponding to data from 2dpf, 3dpf, 5dpf, juvenile and adult, respectively. This data is used to generate a pseudotime ordering of the cells, which is overlaid onto the UMAP in Figure 5G. Genes within the modules are recognisable from our previous analysis, including: modules 2 and 11 containing glia markers *foxd3* and *scn4ab*, respectively, modules 5 and 6 containing proliferation markers *pcna* and *top2a*, respectively, modules 3 and 7 containing indicators of neuronal progenitors *ascl1* and *her4* genes, respectively, and clusters 13, 14, 17, 20 and 19 containing neuronal subpopulation markers *chata*, *nos1*, *tph1b*, *alk* and *cart2*, respectively. **(B)** Antler analysis of the combined data identifies putative pseudotime dynamics of gene expression, with relative pseudotime (pt) overlayed onto the UMAP of combined data (with origin of pseudotime in blue and terminus in red, see scale). Note that the origin of pseudotime aligns with the *sox10* expressing clusters (see Fig. 5E).

**Suppl. Fig. 12.**
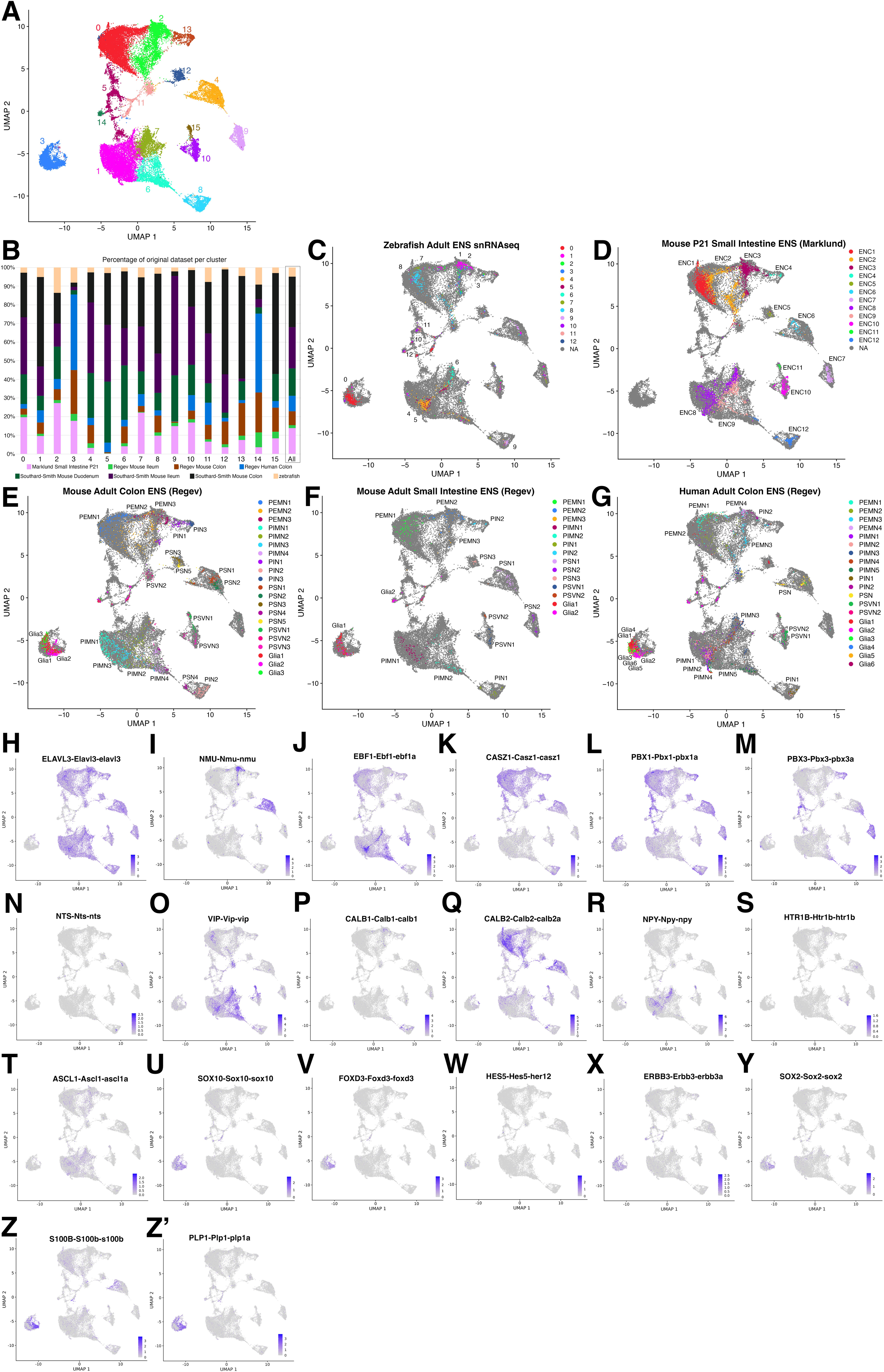
Additional information related to Fig. 6, describing Harmony integration of adult zebrafish neuron snRNA-seq data with published mouse and human scRNA-seq and snRNA-seq data from post-natal or adult ENS neurons and glia: post-natal mouse small intestine (Morarach et al. 2021) (Marklund Lab), adult mouse small intestine and colon and adult human colon (Drokhlyansky et al. 2020) (Regev Lab) and adult mouse small intestine and colon (May-Zhang et al. 2021). **(A)** UMAP representation of cells and nuclei in the integrated dataset coloured by unsupervised Louvain cluster. **(B)** Bar chart depicting the proportional dataset contribution to each cluster and to the total dataset (boxed). **(C-G)** UMAP representation of integrated dataset coloured by original dataset cluster annotations: **(C)** adult zebrafish ENS (this study), **(D)** mouse P21 small intestine (Morarach et al. 2021), **(E)** mouse adult colon (Drokhlyansky et al. 2020), **(F)** mouse adult small intestine (Drokhlyansky et al. 2020) and **(G)** human adult colon (Drokhlyansky et al. 2020). Cell cluster assignments from the May-Zhang et al. study are missing from the publicly deposited databases. **(H-Z’)** Integrated species UMAP coloured by SCTransform normalised metagene expression for the following metagenes (human gene cited here): **(H)** *ELAVL3*, **(I)** *NMU*, **(J)** *EBF1*, **(K)** *CASZ1*, **(L)** *PBX1*, **(M)** *PBX3*, **(N)** *NTS*, **(O)** *VIP*, **(P)** *CALB1*, **(Q)** *CALB2*, **(R)** *NPY*, **(S)** *HTR1B*, **(T)** *ASCL1*, **(U)** *SOX10*, **(V)** *FOXD3*, **(W)** *HES5*, **(X)** *ERBB3*, **(Y)** *SOX2*, **(Z)** *S100B* and **(Z’)** *PLP1*.

